# Incorporating structural information into models of protein evolution

**DOI:** 10.64898/2026.12.08.772403

**Authors:** Tae-Kun Seo, Jeffrey L. Thorne

**Author notes:** Correspondence (T-K S).

## Abstract

Probabilistic models of molecular sequence change have long played important roles in phylogenetic analysis. Recently, probabilistic models that incorporate information from protein tertiary structure but that do not directly represent amino acid sequence data have shown promise for phylogenetic inference. Here, we suggest new models of protein change in which structural information is combined with amino acid sequence information. By combining 20 amino acid states and 20 structural states, we represent each position in a protein sequence with one of 400 (20^2^) possible character states and model the changes between these 400 states via a continuous-time Markov process. Through theoretical investigation and empirical data analysis, we show how conventional 20-state amino acid models and recently proposed 20-state structural models can be related within a 400-state framework.

## INTRODUCTION

For studies in molecular phylogenetics, various statistical models for character substitution have been developed to describe complex patterns of nucleotide or amino acid sequence evolution. A continuous-time Markov process (Karlin and Taylor 1975) is adopted to describe these models with various assumptions and relevant parameters. Nucleotide substitution models are typically represented by 4 × 4 rate matrices in which relative occurrences of substitutions among 4 nucleotides are defined. The simplest 4-state model is the Jukes-Cantor model (Jukes and Cantor 1969). Models of nucleotide substitution have subsequently become more complicated and more realistic by separating transitions and transversions (Kimura 1980), allowing different frequencies for different nucleotide types (Felsenstein 1981), and allowing nucleotide frequency differences and differentiating between transitions and transversions (HKY model; Hasegawa et al. 1985). Purine-purine transitions and pyrimidine-pyrimidine transitions were further differentiated from one another by Tamura and Nei (1993) and, most generally, all pairs of the 4 nucleotide types were separately considered (Tavaré 1986). The mathematical structure of a Markov process for 4-state nucleotide substitution models can be extended to design 20-state amino acid (AA) substitution models (e.g., Dayhoff and Eck 1968; Jones et al. 1992; Whelan and Goldman 2001; Le and Gascuel 2008) as well as 61-state codon substitution models (e.g., Muse and Gaut 1994; Goldman and Yang 1994). Whereas synonymous substitutions are ignored in a 20-state AA model, they are explicitly treated in codon models and they can be utilized to detect natural selection by comparing rates of synonymous and nonsynonymous substitutions. For a general overview of 4-state, 20-state and 61-state substitution models, see Felsenstein (2004) or Yang (2014).

When there are many available models, we naturally encounter the problem of model comparison and selection. Likelihood-based criteria such as the likelihood ratio test, the Akaike information criterion (AIC; Akaike 1974) and the Bayesian information criterion (Schwarz 1978) have been adopted for phylogenetic model selection (Posada and Crandall 1998). When calculating scores of different models under these criteria, the input data should be identical. However, for comparing 4-state, 20-state and 61-state models with one another, an appropriate conversion should be employed so that converted input data may be identical. Via such a conversion, all substitution models of 4-state, 20-state and 61-state characters can be statistically compared under a likelihood framework (Seo and Kishino 2008, 2009). Conversion procedures can also be applied to compare 20-state AA models with reduced AA models that have a state dimension of less than 20 (Seo and Thorne 2025).

Attempts have been made to improve studies of amino acid sequences by utilizing protein structure (for a review, see Puente-Lelievre et al. 2025, Ferreiro et al. 2026). For efficient search for protein structure and structural alignment, van Kempen et al. (2024) designed a conversion of structural information to 1-dimensional sequences which are composed of 20 characters that are referred to as characters of the 3Di alphabet. Due to the conversion into a 1-dimensional string, conventional algorithms for sequence search and sequence alignment (e.g., Steinegger and Söding 2017) can be easily adapted to algorithms that consider protein structure. Because artificial intelligence (AI) can now quickly and accurately predict protein tertiary structure from protein sequences (e.g., Jumper et al. 2021; Heinzinger et al. 2023), 3Di sequences can now be quickly and accurately inferred from AA sequences.

Sequences of 3Di characters have been used for phylogenetic analysis (Puente-Lelievre et al. 2023; Garg and Hochberg 2025; Kim et al. 2025; Moi et al. 2025). Due to AA and 3Di characters both having 20-state alphabets, the conventional approach of AA models for estimating phylogeny can be adapted to 3Di sequence data. For example, pairwise distances between 3Di sequences have been estimated and used to reconstruct phylogenetic trees (Moi et al. 2025). As in the cases of Dayhoff, JTT, WAG and LG AA models (Dayhoff and Eck 1968; Jones et al. 1992; Whelan and Goldman 2001; Le and Gascuel 2008), 20 × 20 substitution rate matrices for 3Di sequences have been empirically estimated from a large dataset for use in maximum likelihood (ML) phylogenetic estimation (Garg and Hochberg 2025). Under an ML framework, partition analysis (Lanfear et al. 2012, 2014; Seo and Thorne 2018) is often adopted, in which AA sequences and 3Di sequences can be handled as separate partitions (Puente-Lelievre et al. 2023). Partition analysis has been conventionally adopted for multilocus genes or multiple alignment partitions as an alternative to sequence concatenation. When heterogeneity of partitions is suspected, we deal with those partitions independently during ML estimation by allowing separate parameters. Heterogeneity of AA and 3Di partitions seems apparent. However, their independence may be weak because the latter is typically derived from the former via either experimental or computational approaches.

In this study, we jointly consider the AA and 3Di character states at each position in a protein sequence. This yields 400 (20^2^) possible states and represents a possible way to incorporate both 3Di and AA information into phylogenetic analysis without assuming that these two information types are completely independent of one another. We then consider and evaluate various ways to model evolution of these 400-state characters. Via a suitable conversion procedure, we show that 20-state AA models and 20-state 3Di models can be considered special cases of the 400-state models, and this allows conventional model comparison to assess the relative statistical fits of the 400-state evolutionary models, the 20-state AA models, and the 20-state 3Di models. We also suggest some modifications of two-partition analysis so that implied evolutionary models can be more realistic.

### THEORY

#### Two types of 20-state Markov models

We use *A*_*i*_ and *A*_*j*_ to represent AA types that belong to the set **A** of 20 possible amino acid types,

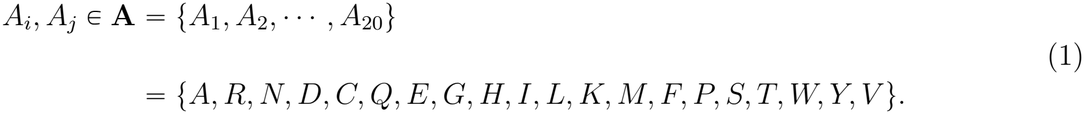

For 20-state conventional time-reversible amino acid (AA) replacement models (e.g., Dayhoff and Eck 1968; Jones et al. 1992; Whelan and Goldman 2001; Le and Gascuel 2008), we define the instantaneous transition rate as

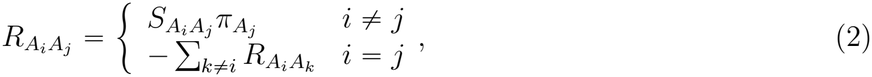

where 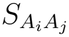 will be referred to as an exchangeability coefficient (EC) and where 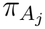 is the stationary frequency of amino acid *A*_*j*_. The 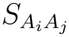 are normalized so that 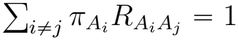. Because time-reversibility is assumed, 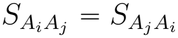.

In a similar way to the conventional AA model, we can consider a substitution model of protein structure (Garg and Hochberg 2025). Under this framework, structural information is quantized into 20 characters, which are referred to as 3Di characters. The 20-state residues *B*_*i*_ and *B*_*j*_ will represent 3Di character types belonging to the set **B**,

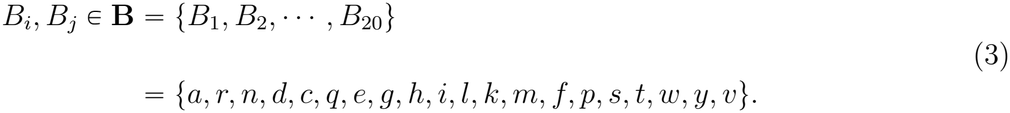

Note that we use lower-case single letters for the 3Di character types but upper-case single letters for the AA types. In a similar way to (2), we define instantaneous transition rates between 3Di characters *B*_*i*_ and *B*_*j*_ as

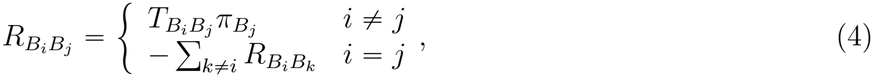

where the 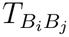 are ECs derived from protein structural information and where 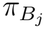 is the stationary frequency of the 3Di character *B*_*j*_. The 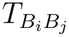 are normalized so that 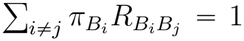. Time-reversibility is assumed so that 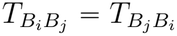.

Consider a 400-state residue *r* ∈ **A** × **B** which is a combination of 20-state residues *a* and *b*

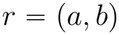

where *a* ∈ **A** and *b* ∈ **B** of (1, 3).

We define *α*_*r*_ and *β*_*r*_ to be the 20-state characters that *r* encodes within **A** and **B** respectively.

Then *r* can be represented as

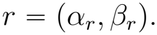

When the 400-state stationary frequencies *π*_*r*_ are given or empirically obtained from the data being analyzed, we can derive marginalized frequencies 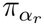 and 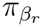 by summing corresponding 400-state frequencies,

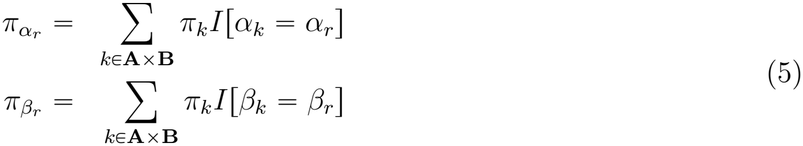

where *I*[·] is an indicator function. Alternatively, 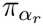 and 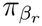 can be *a priori* provided by 20-state substitution models for AAs (2) and 3Di character types (4).

### 400-state Markov model : Type-G

First, consider the most complex 400-state model in our framework. In principle, we can straightforwardly extend the GTR model of 4-state nucleotide substitution (Tavaré 1986) to 400 states and consider the instantaneous rate as

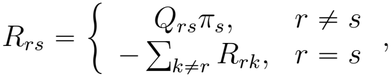

where *Q*_*rs*_ = *Q*_*sr*_ for time-reversibility. Because there are a large number of *Q*_*rs*_ ECs (400 ×399/2 = 79800) in a 400-state rate matrix, treating the *Q*_*rs*_ as free parameters would often be impractical even for a large data set. Therefore, alternative models with fewer free parameters for 400-state rate matrices are desirable.

Consider the following instantaneous transition rates among 400 states,

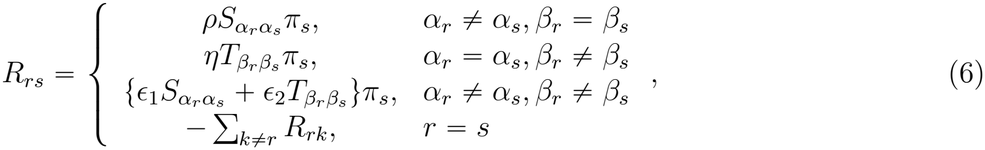

where the ECs of 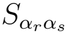 and 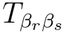 are from (2) and (4). This model is a rather ‘general model’ under the framework of our new models and we will refer to it as the Type-G model.

For identifiability, we need to set either *ρ* or *η* to one. The model of (6) is relevant to 20-state AA models of (2) and the 20-state 3Di models of ( 4) because it utilizes their ECs. It also allows simultaneous substitution of AA and 3Di characters by using the *ϵ*_1_ and *ϵ*_2_ parameters. Many possible ways to define rates for simultaneous change of AA and 3Di characters could be considered. For example, simultaneous substitution rates could be assumed to be proportional to 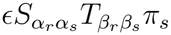. However, (6) is explored here because it can be considered an extension of the models that we outline below.

Whereas a 400-state GTR model has 79,800 ECs that would be freely estimated, the 400-state model of (6) can employ the 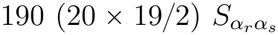 ECs from an empirically estimated AA model and the 190 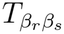 ECs from an empirically estimated 3Di model. This means that only 3 additional parameters need to be estimated (i.e., either *ρ* or *η* and *ϵ*_1_ and *ϵ*_2_) to specify the rates of (6).

However, the 400-state model of (6) requires substantially more computation for evolutionary inference than do 20-state models. This is because both the calculation of transition probabilities and their use in Felsenstein’s pruning algorithm (Felsenstein 1981) are more computationally demanding when calculating likelihoods with 400-state models than with 20-state models. To reduce computation, we modified the rate matrix of (6) and developed the Type-A, Type-B and Type-P models that are described below.

### Nested 400-state Markov models : Type-A

The Type-A model is nested within the Type-G model of (6). By setting *ϵ*_1_ = 0, *ϵ*_2_ = 1 and *η* = 1 in (6), we obtain the following instantaneous transition rates among 400 states,

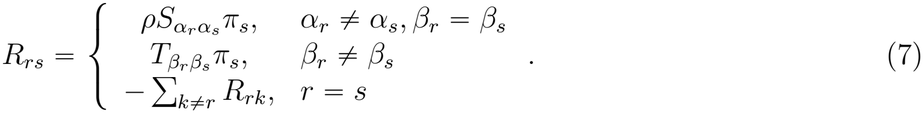

The relationship of (2) and (4) to (7) is similar to that between a 20-state amino acid model and the 61-state codon models in which synonymous codons are lumpable into 20 states (Seo and Thorne 2025). Lumpability (Kemeny and Snell 1976) also holds in (7). That is, for all *r* within *β*_*r*_, summation of all rates whose destination belongs to *β*_*s*_ is 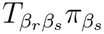, which is equivalent to the rate of the 20-state model (4). Therefore, we adopted the approach of Seo and Thorne (2025) to derive the transition probabilities of (7). The relationship of synonymous substitution to nonsynonymous substitution in Seo and Thorne’s (2025) codon model is analogous to that of *A*_*i*_’s substitution to *B*_*i*_’s substitution. We borrow notation for their codon model and represent the 400 × 400 matrix of (7) as **R**^(*NS*)^ and separate it into the off-diagonal block matrix **R**^(*N*)^ and the diagonal block matrix **R**^(*S*)^

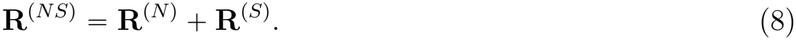

The diagonal block matrix **R**^(*S*)^ is composed of 20 × 20 rate matrices 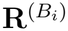 multiplied by the *ρ* parameter,

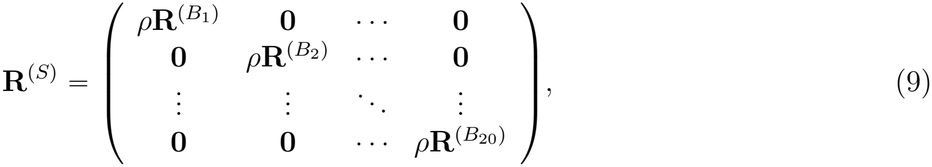

where **0** is a 20 × 20 zero matrix. 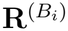 is similar to but slightly different from the matrix of (2). 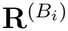 utilizes the same ECs 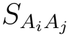 of (2) but utilizes the 400-state frequency *π*_*j*_ instead of the 20-state frequency 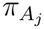. The sum of 20 *π*_*j*_’s within the 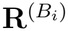 block is 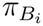, which is why the superscript index ‘(*B*_*i*_)’ is attached to 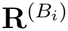. Whereas we normalize ECs of (2) with 20-state 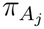 frequencies, we do not do so for ECs within 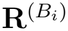 and we simply adopt identical ECs of (2), which is for the convenience of the analytic formulae.

The off-diagonal block matrix **R**^(*N*)^ is composed of 20 × 20 block matrices 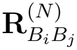,

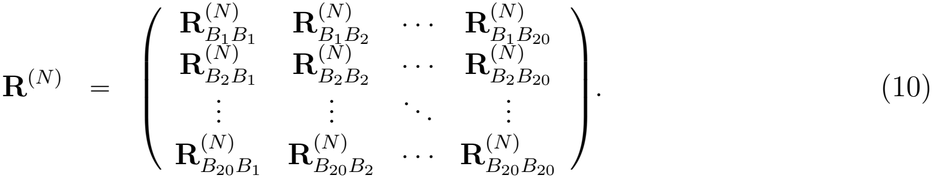

Here, for 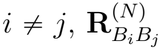 utilizes the same ECs of 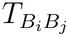 in (4) but different 400-state *π*_*j*_ stationary frequencies as follows,

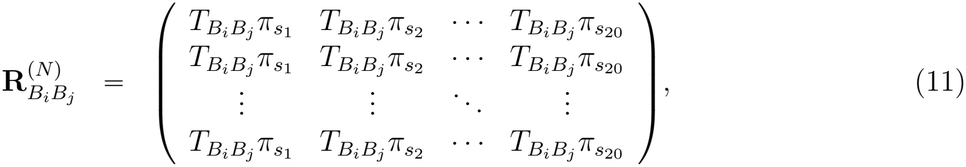

where the *s*_*i*_ are 400-state characters that encode *B*_*j*_ and where 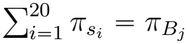.

The block matrix 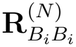 within **R**^(*N*)^ in the diagonal position is defined as

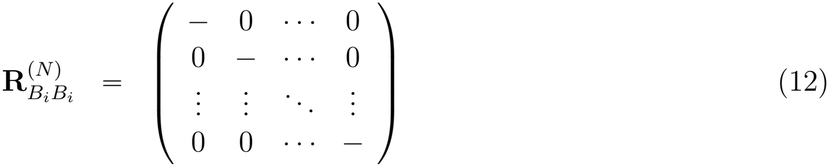

where all off-diagonal elements are zero and where diagonal elements are the negative sum of all entries in the same row of 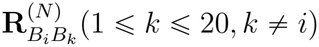.

Following Seo and Thorne (2025), we note

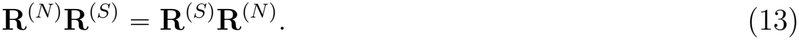

This means

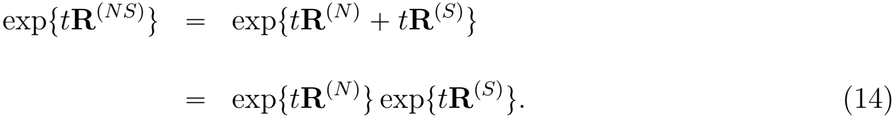

Then, we obtain the following transition probabilities in a similar way to equation (25) of Seo and Thorne (2025),

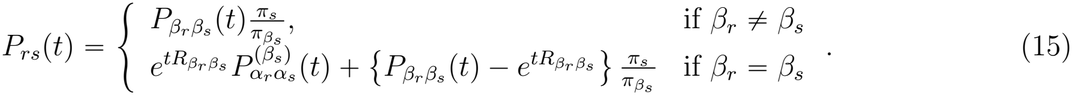

where 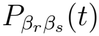 is a 20-state transition probability among *B*_*i*_’s (*B*_*i*_ ∈ **B**) derived from the model (4) and 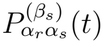 is a 20-state transition probability among *A*_*i*_’s (*A*_*i*_ ∈ **A**) which is derived from 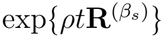 of (9). 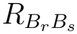 is what is defined in (4).

In (9), we considered a simple case where ECs of 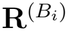 and *ρ* are identical for all 20 diagonal block matrices. We note that this condition can be relaxed (Seo and Thorne 2025) and that ECs and *ρ* parameters in (9) can vary as follows,

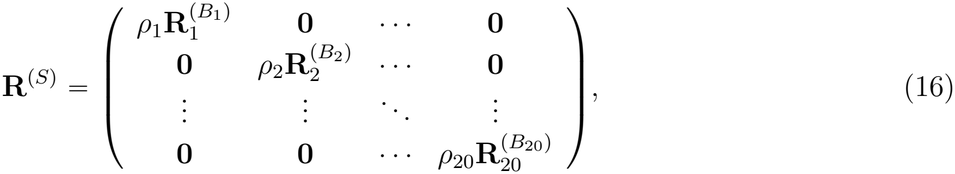

where the *i*th block is multiplied by a different *ρ*_*i*_ and 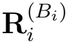 can have different ECs. For example, ECs of the first diagonal block could come from the LG model (Le and Gascuel 2008), ECs of the second diagonal block could come from the WAG model (Whelan and Goldman 2001), etc. In this extended case, (15) also holds, in which case 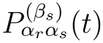 is obtained from 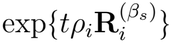. We note that assigning different *ρ*_*i*_’s may be biologically meaningful. For example, a high *ρ*_*i*_ estimate will imply a high amino acid substitution rate when the structure is occupied by a *B*_*i*_ 3Di character (see Results and Discussion).

A computational advantage of the Type-A model of (7) compared to the Type-G model of (6) is that an analytic formula of (15) is available. Typically, recalculation of eigenvalues and eigenvectors of the rate matrix is required when updating rate parameters during maximum likelihood optimization. This kind of recalculation is not required for the Type-A model because an analytic form of transition probabilities is available. The advantage becomes larger when the *ρ*_*i*_ values can vary among different diagonal blocks as in (16). Calculation of eigenvalues and eigenvectors for each 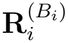 is required only once at the beginning of ML optimization.

We note that the *ρ* parameter of the Type-A model should be interpreted with caution. Whereas we assign 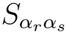 to 7600 non-diagonal entries, we assign 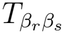 to 152000 non-diagonal entries. Therefore *ρ* = 1 does not represent equal occurrence of AA and 3Di substitution. For the *ρ* parameter to be a fair measure to denote relative occurrence of AA substitution, we focus on the amounts of substitution caused by single substitution of either a 3Di or an AA character during unit time *t* = 1 and define *b*^(*n*)^ and *b*^(*s*)^ as follows.

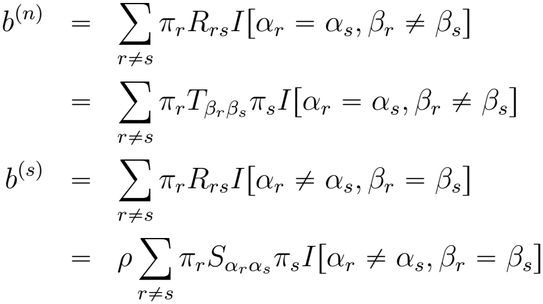

where we allow single substitution of either a 3Di or an AA character.

Let us define *ρ*^(0)^ as the *ρ* that satisfies *b*^(*s*)^ = *b*^(*n*)^. That is,

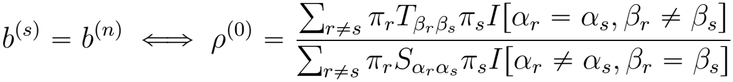

Then we can use *ρ*/*ρ*^(0)^ as a measure for how frequently AA substitution occurs with respect to 3Di substitution. When different *ρ*_*i*_’s are assigned in diagonal blocks of Eq (16), we assume 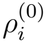 varies with 3Di state, where 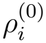 is defined as

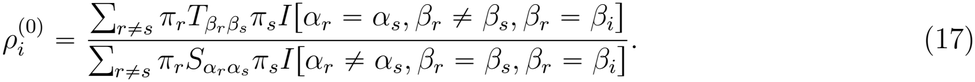

We can accept 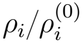 as a measure of relative occurrence of AA substitution with respect to 3Di substitution when the site is occupied by a *B*_*i*_ 3Di character.

The 20-state 3Di substitution model of (4) is nested within the Type-A model. This is analogous to a situation where a 20-state amino acid model is nested within a 61-state codon model (Seo and Kishino 2008; Seo and Thorne 2025). When *ρ* is infinite, *P*_*rs*_(*t*) of (15) becomes 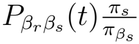 and the following relationship holds,

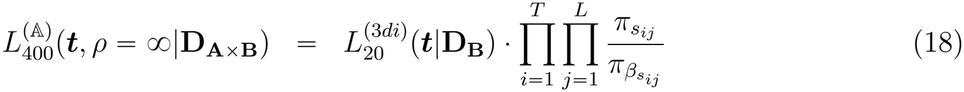

where *s*_*ij*_ is a 400-state residue at the *j*th site of the *i*th taxon and 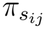 is its stationary frequency. 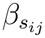 is a 20-state 3Di character encoded by *s*_*ij*_ and 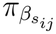 is its stationary frequency. **D**_**A**×**B**_ is a 400-state data set; 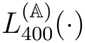 is the likelihood of the 400-state Type-A model of (7) and 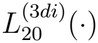 is the likelihood of the 20-state 3Di substitution model of (4). Note that the branch length vector ***t*** is identical in both likelihoods. We will refer to 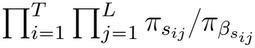 as an ‘SK-P0-like factor’ following the previous naming scheme (Seo and Thorne 2025). Using the relationship of (18), we can regard the 20-state 3Di substitution model as a 400-state model in which AA substitutions are completely saturated. It was noted that a 20-state AA substitution model can be quantitatively compared with a 61-state codon model by using an SK-P0-like factor (Seo and Kishino 2008, 2009; Seo and Thorne 2025). Likewise in our current setting, a 20-state 3Di substitution model can be quantitatively compared with a 400-state model by using an SK-P0-like factor.

### Nested 400-state Markov model: Type-B

The Type-B model is another nested model within the Type-G model. By setting *ϵ*_1_ = 1, *ϵ*_2_ = 0 and *ρ* = 1 in (6), we obtain the following instantaneous transition rates among the 400 states

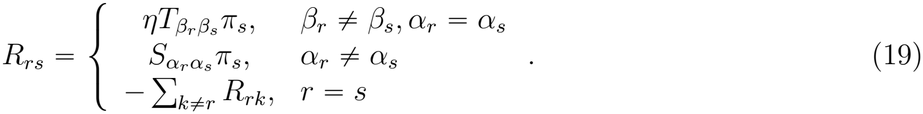

In contrast to the Type-A model of (7) where 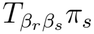 is the rate for simultaneous substitution, 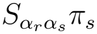 is the simultaneous substitution rate in the Type-B model. We note that the structure of the Type-B model is similar to that of the Type-A model if we appropriately rearrange the order of 400 states. After rearrangement, we can define **R**^(*S*)^ in a similar way to (9) as

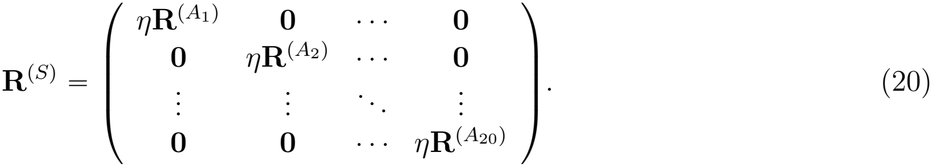

The sum of 20 *π*_*j*_’s within 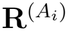 is 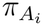 and the ECs 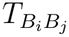 of (4) are incorporated into 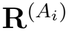. Furthermore, in a similar way to how **R**^(*N*)^ was defined in (10) for the Type-A model,

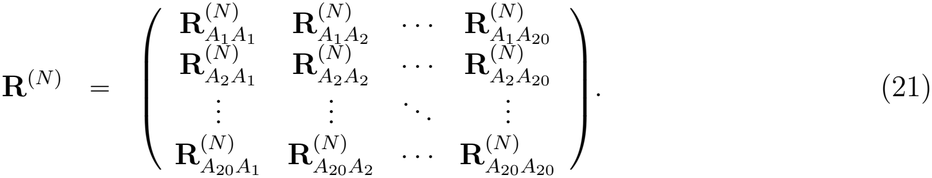

Here, for 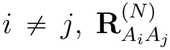 utilizes the 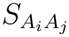 ECs for 20-state amino acid replacement (see (2)) but different 400-state stationary frequencies *π*_*j*_’s as follows,

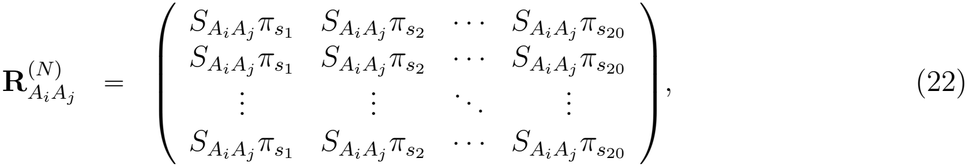

where *A*_*i*_, *A*_*j*_ ∈ **A** and 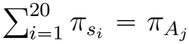. The block matrix 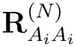 within **R**^(*N*)^ is defined in a similar way to (12). The transition probabilities of the Type-B model are

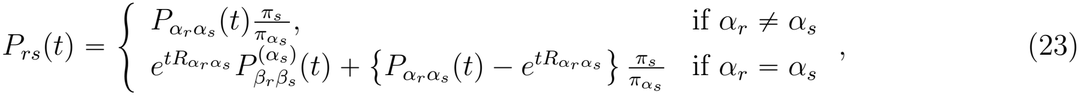

where 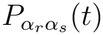 is a 20-state transition probability among *A*_*i*_’s (*A*_*i*_ ∈ **A**) derived from the model (2), 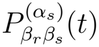 is a 20-state transition probability among *B*_*i*_’s (*B*_*i*_ ∈ **B**) which is derived from 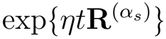 of (20), and 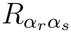 is what is defined in (2).

As in the Type-A model, we can allow different *η*_*i*_’s and different ECs in diagonal blocks of (20),

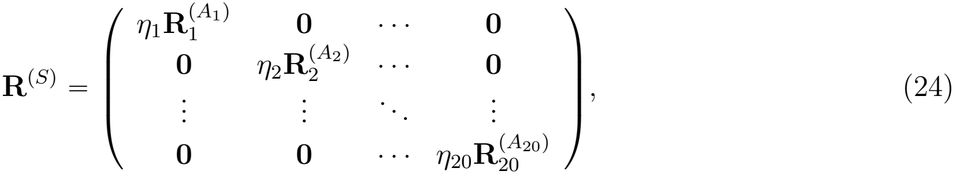

In this extended case, we note that (23) also holds, in which case 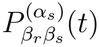 is obtained from 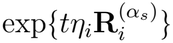. This also can be proved by applying Seo and Thorne’s (2025) proof.

As we defined *ρ*^(0)^ and 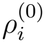 in the Type-A model, we define *η*^(0)^ and 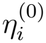 so that *η*/*η*^(0)^ and 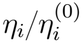 properly represent how frequently 3Di substitution occurs with respect to AA substitution,

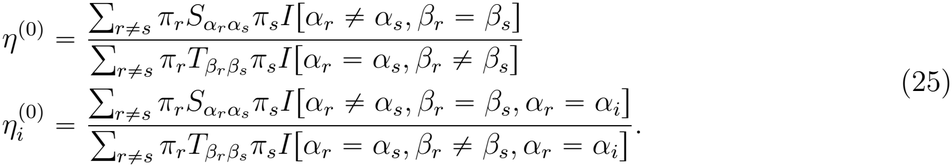

We can then use 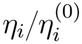 as a measure of relative occurrence of 3Di substitution with respect to AA substitution when the site is occupied by an *A*_*i*_ AA character.

Due to the similarity of mathematical structure, the computational advantage of the Type-A model over the Type-G model straightforwardly applies to the Type-B model. As in the Type-A model, recalculation of eigenvalues and eigenvectors of the rate matrix is not needed when optimizing rate parameters of *η*_*i*_.

In a similar way to (18), we can derive a likelihood relationship between the Type-B model and the 20-state AA substitution model when *η*_*i*_’s are infinite,

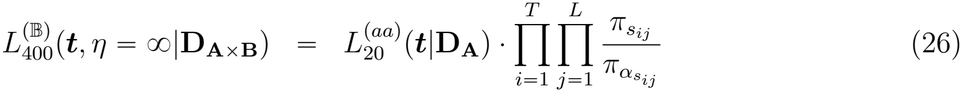

where 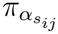 is the stationary frequency of a 20-state AA character 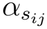 encoded by a 400-state residue 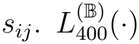 is the likelihood of the 400-state Type-B model of (19) and 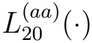 is the likelihood of the 20-state AA substitution model of (2). The SK-P0-like factor of 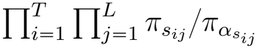 makes it possible to compare 20-state AA models with other 400-state models. Using the relationship of (26), we can regard the 20-state AA substitution model as a 400-state model in which 3Di substitutions are completely saturated.

### 400-state Markov models : Type-P

Whereas Type-A and Type-B models are nested in Type-G, the Type-P model is rather independent of Type-G. In the Type-P model, we define instantaneous rates among 400 states as follows,

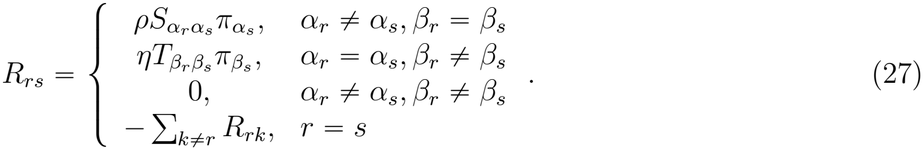

That is, we do not allow simultaneous substitutions of 3Di and AA characters during infinitesimal time and assign a zero rate for these events. This is the model in which we implicitly assume independence between 3Di and AA substitutions, from which we can derive the factorization of the stationary frequency: 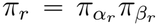. We note that the Type-P model cannot be derived from the Type-G model of (6) by simply setting *ϵ*_1_ = *ϵ*_2_ = 0. The critical difference is in the multiplying factors of stationary frequency. Whereas the 400-state stationary frequency *π*_*s*_ is multiplied by ECs in Type-G, -A and -B models, 20-state stationary frequencies 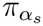 or 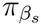 are multiplied in (27). This subtle difference makes it possible to derive transition probabilities analytically and perform fast computation (see below).

Just as the 400-state **R**^(*NS*)^ rate matrices of the Type-A and Type-B models can be expressed as a sum of 400-state **R**^(*S*)^ and **R**^(*N*)^ matrices, we can express the 400-state **R**^(*NS*)^ rate matrices for the Type-P model as a sum of **R**^(*S*)^ and **R**^(*N*)^ matrices. The **R**^(*S*)^ matrix for the Type-P model is defined as

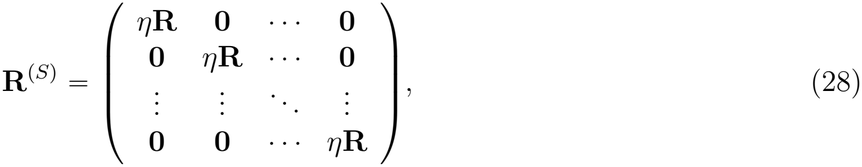

where the 20 × 20 diagonal block matrices **R** are all identical to the matrix of (4). That is, 20-state frequencies of 3Di characters, not 400-state frequencies, are multiplied by ECs within the diagonal **R**. The **R**^(*N*)^ of the Type-P model matches the **R**^(*N*)^ of the Type-B model (see (21)) except that the sub-matrix 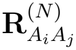 is defined as the following diagonal matrix.

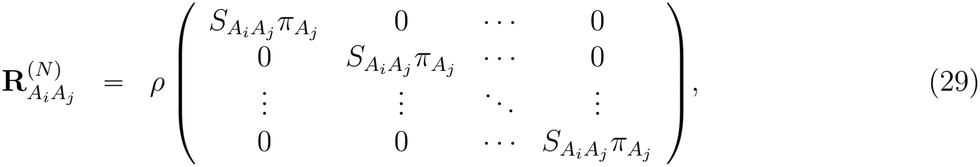

where the 20-state amino acid frequency 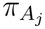, not the 400-state frequency, is multiplied by 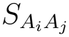. Note the difference between (29) and the Type-B model’s submatrix of (22).

We follow Seo and Kishino (2009) to derive transition probabilities of the Type-P model because the relationship of matrices in (8, 21, 28, 29) is similar to the structure of a 64-state DNA model derived from a 4-state DNA model. We briefly explain how to derive transition probabilities of (27) among 400 states. Because the matrix of **R**^(*S*)^ of (28) is a diagonal block matrix, its exponentiation is also a diagonal block matrix. We can make **R**^(*N*)^ of the Type-P model become a diagonal block matrix by rearranging the order of character states and then exponentiate it and recover the original order of character states (Seo and Kishino 2009). Using the analytic form of the exponential of **R**^(*S*)^ and **R**^(*N*)^ and using commutativity of (13), we obtain transition probabilities during unit time as follows,

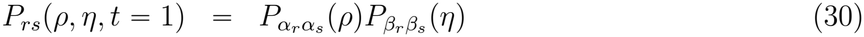

where 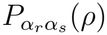 is obtained from the exponential of the rate matrix of (2) during a time duration *ρ* and 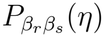 is obtained from the exponential of the rate matrix of (4) during a time duration *η*.

Another way of deriving (30) is to utilize conventional matrix theory of the Kronecker sum (Lancaster and Tismenetsky 1985). The Kronecker sum of two square matrices **C** and **D** is defined as

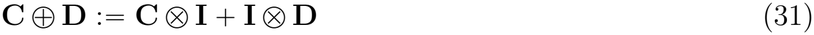

and its exponential is the Kronecker product of the exponentials of the two matrices,

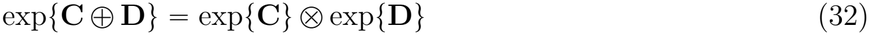

When we replace **C** with *ρ* times the rate matrix of (2) and **D** with *η* times the rate matrix of (4), we can represent (27) as **C** ⊕ **D** and obtain the equality of (30). We note that the rate matrix of a 64-state DNA model converted from a 4-state DNA model (Seo and Kishino 2009) can be represented as the Kronecker sum of three 4 × 4 matrices in a similar way to (31). In this case, the transition probability matrix will be given as the Kronecker product of three 4 × 4 matrices in a similar way to (32). The resulting transition probabilities are identical to those derived from Seo and Kishino’s (2009) approach.

To make the Type-P model easier to handle, we assume each branch has a unit time duration *t* = 1 and its own parameters *ρ* and *η*. Utilizing Seo and Kishino’s theory (2009) which factors a 64-state likelihood into the product of 4-state likelihoods, we can separate the 400-state likelihood of the Type-P model into the product of 20-state likelihoods,

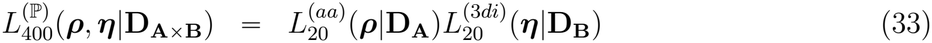

where 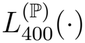 is the 400-state likelihood of the Type-P model (27) and 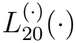 are the 20-state likelihoods derived from the models of (2, 4). ***ρ*** and ***η*** are the vectors of *ρ* and *η* parameters in each branch. Because we assume *t* = 1 in each branch and we use exactly the same 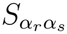 and 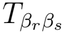 normalized as in (2, 4), the amounts of AA change and 3Di change in each branch are equal to *ρ* and *η* respectively. Thus, ***ρ*** and ***η*** of (33) correspond to vectors of branch lengths measured with a 20-state AA model and a 3Di model of (2, 4) respectively. That is,

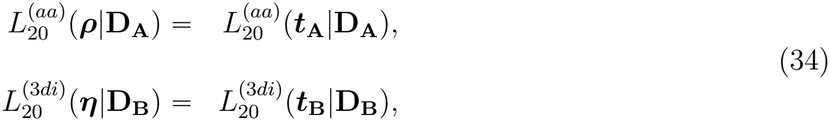

where 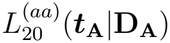 is the likelihood of a 20-state AA model which is also included in (26) and 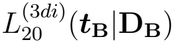 is the likelihood of a 20-state 3Di model which is also included in (18).

When both *ρ* and *η* are infinite, the transition probabilities of the Type-P model in (30) become stationary probabilities so that

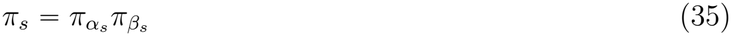

That is, in the Type-P model, we implicitly assume that the two types of 20-state frequencies are independent and that the stationary frequency of a 400-state character is given as the product of 20-state stationary frequencies. As we show in empirical data analysis (see the Results and Discussion section), this is a rather unrealistic assumption. We can reduce this disadvantage via optimizing 20-state frequencies.

The likelihood factorization of (33) implies that we can substantially reduce computation by performing the 20-state pruning algorithm twice (right-hand side) instead of performing the 400-state one (left-hand side). Because computation is fast, we can increase the number of parameters to be estimated. For example, in the application of the Type-G model of (6), we typically estimate branch length *t* in each branch but estimate a single *ρ* or *η* which is common for all branches. In principle, it is possible to allow each branch to have its own branch-wise *ρ* or *η* parameters. However, branch-wise estimation of those parameters will require a lot of computation and thus will be impractical. In contrast, branch-wise estimation of both *ρ* and *η* is quite fast under each framework of 20-state likelihoods and *ρ* and *η* correspond to branch lengths in 20-state models. As mentioned above and as shown in empirical analysis (see Results and Discussion), the disadvantage of the unrealistic assumption of 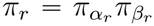 is offset by the advantage of the increased likelihood caused by increased parameters *ρ*’s or *η*’s, and the model fit of Type-P is greatest in our likelihood framework (see Results and Discussion).

### Improving the Type-P model via stationary frequency update

In the Type-P model of (27), we multiplied 20-state frequencies 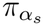 or 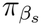 by 20-state ECs. These frequencies can be obtained from the given 20-state models of AA (e.g., Dayhoff and Eck 1968; Jones et al. 1992; Whelan and Goldman 2001; Le and Gascuel 2008) or 3Di substitution (Garg and Hochberg 2025). When we adopt 400-state frequencies derived from a large data set such as D4061M (see Results and Discussion), 20-state frequencies can be derived from 400-state frequencies using marginalization of (5). In the conventional application of a 20-state amino acid model, frequencies obtained from the data being analyzed (denoted as the ‘+F’ option) are known to improve the likelihood score (Cao et al. 1994). The use of empirical frequencies from the data being analyzed is impractical for a 400-state model due to high dimensionality and scarcity of data. Empirically obtained frequencies are subject to stochastic variability and may not properly represent the true evolutionary process. Therefore, we suggest adopting frequencies derived from a large data set and adjusting them via ML optimization so that adjusted frequencies may fit well to the data being analyzed. Adjusting frequencies is impractical for Type-G, -A and -B models due to heavy computation. However, it is practical for the Type-P model owing to fast computation.

In the Type-P model, there are a total of 38 free parameters of 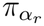 and 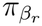 because the sums of 20 AA frequencies and 20 3Di frequencies should be one respectively. In principle, we can estimate all 38 free parameters with the ML method. However, when computational time and resources are limited, we may have to choose some of the 38 free parameters. Here, we suggest how to determine the order of priority among 40 frequencies to be selected for ML estimation. We note that this approach also can be applied to the conventional AA sequence analysis as an alternative to the +F option.

Let us denote 20-state frequencies provided by the database as 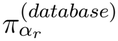 or 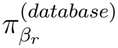, and let us denote 20-state frequencies derived from observed frequencies as 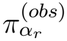 or 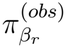. We attempt to measure the discrepancy between two corresponding quantities and assign high priority for ML estimation to frequencies having a large discrepancy. We arrange 40 items of 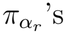 and 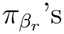 in decreasing order of

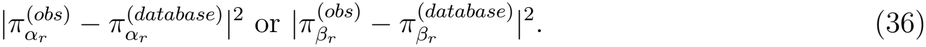

In applying the Type-P model, we first adopt 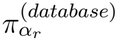 or 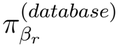 as initial values for (27). From the order obtained with (36), we select the first *K* elements of either 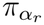 or 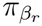 and perform optimization.

Let us consider the situation where we optimize *π*_*i*_ which belongs to the *K* selected parameters. When *π*_*i*_ is updated, we should adjust the other 19 *π*_*j*_(*j* ≠ *i*)’s belonging to the same set of either **A** or **B** of (1, 3) in order to maintain the total sum at one. When *π*_*i*_ is updated to *π*_*i*_ + Δ, we multiply (1 − *π*_*i*_ − Δ)/(1 − *π*_*i*_) by each of the other 19 *π*_*j*_’s in order to maintain the total sum at one. Because the same number is multiplied by each of the 19 *π*_*j*_’s, relative proportions among 19 *π*_*j*_’s do not change even when *π*_*i*_ is updated. When *K* selected parameters are updated one by one with this strategy, relative proportions among the unselected 40 − *K* parameters are unchanged and only relative proportions among *K* selected parameters are variable. Because the entries of the rate matrix define relative occurrence of substitution, allowing flexibility for the selected *K* parameters has the effect of making the model closer to the data being analyzed while keeping relative proportions with a large database for unselected parameters.

### Comparing informativeness of AA and 3Di character evolution

We note that the likelihoods of a 20-state AA model and a 20-state 3Di model cannot be directly compared because their input data are based on different recoding schemes and are not identical. However, the two models can be compared if we properly consider SK-P0-like factors (Seo and Thorne 2025). Via this type of comparison, we can see which is more informative between AA and 3Di data.

With the Type-A model, we showed in (18) that the 20-state likelihood 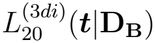 of the 3Di model can be regarded as a 400-state likelihood where AA substitutions are completely saturated. Likewise, with the Type-B model, we showed in (26) that the 20-state likelihood 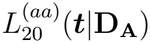 of the AA model can be regarded as a 400-state likelihood where 3Di substitutions are completely saturated. Because we showed the equality in (34), we can derive similar results with the Type-P model. In (33), when AA and 3Di substitutions are completely saturated respectively, we obtain the following relationships,

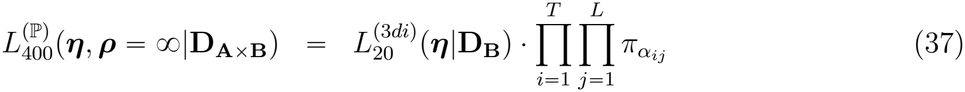

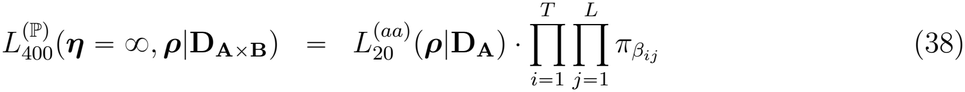

where *α*_*ij*_ and *β*_*ij*_ are AA and 3Di states respectively at the *j*th site of the *i*th taxon and the corresponding *π*’s are their stationary frequencies. Frequency products on the right-hand side are defined as SK-P0-like factors of the Type-P model. Note that SK-P0-like factors of (18, 37) and those of (26, 38) are not identical, even though the reduced 20-state model is identical. This is because the assumptions are different in the nesting models. Because the Type-P model implicitly assumes independence of 20-state frequencies as represented in (35), the 400-state frequency 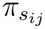 of (18, 26) is factored into 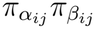 under the Type-P model, which leads to (37, 38). We note that model comparison results using (37, 38) and using (18, 26) are not different in spite of the different SK-P0-like factors.

### Rate heterogeneity among sites (RHAS) with the Type-P model

As we noted in (34), ***ρ*** and ***η*** are vectors of branch lengths measured in a 20-state AA model and a 3Di model. Let us consider rate heterogeneity among sites (RHAS) for ***ρ*** and ***η***. We assume two independent distributions, one of which is common to all entries of ***ρ*** and the other of which is common to all entries of ***η***. Although various kinds of RHAS are applicable under our framework, we describe our method via a discrete gamma distribution (Yang 1994). We consider two sets of (*p*_*r*_, *c*_*r*_) and (*q*_*s*_, *d*_*s*_) pairs for ***η*** and ***ρ*** variability respectively, satisfying

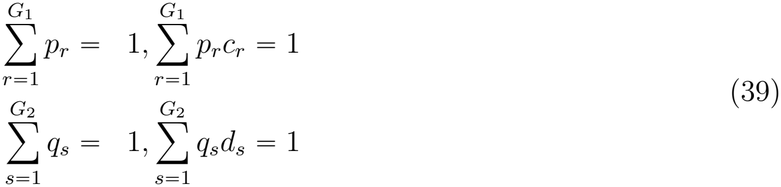

where *G*_1_ and *G*_2_ are the numbers of discrete categories for ***η*** and ***ρ*** respectively. *c*_*r*_ and *d*_*s*_ are rate-multiplying factors for the *r*-th and *s*-th rate categories at each site.

From (33), we derive the following equality,

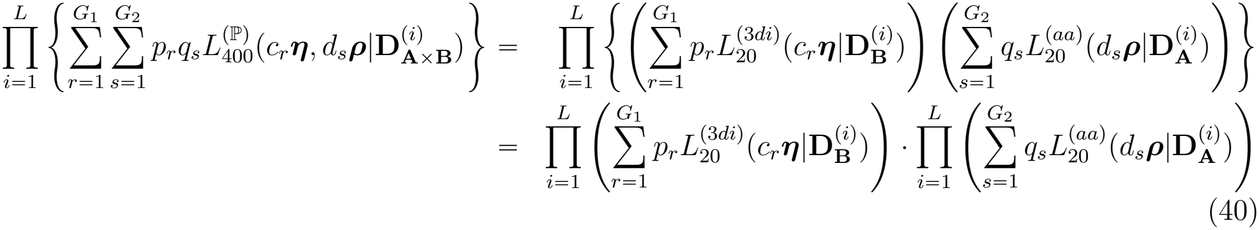

where the superscript index (*i*) indicates aligned column position at *i*th site. The right-hand side is the product of 20-state likelihoods in which an individual discrete gamma distribution is assumed. From (40), we can see (33) can be easily extended to the case of RHAS when an independent bivariate distribution is assumed.

After obtaining ML estimates 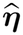 and 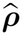, we can calculate the posterior probability for the *i*-th aligned column to belong to the (*r, s*) category among *G*_1_ × *G*_2_ categories as

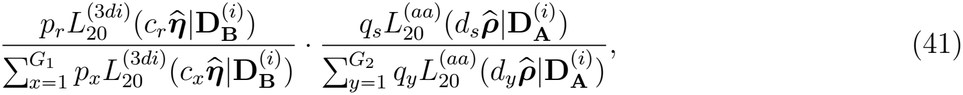

which is simply the product of two posterior probabilities that 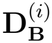 belongs to the *r*-th category and 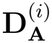 belongs to the *s*-th category.

When *G*_1_ and *G*_2_ are even, we can merge *G*_1_ and *G*_2_ groups into two groups respectively so that we can easily interpret the meaning of the resulting 4 groups as (high,high), (high,low), (low,high) and (low,low) substitution of (3Di, AA) characters. These will be denoted by (+/+), (+/-), (-/+) and (-/-) signs in our empirical data analysis later.

Due to the assumption of independence between AA and 3Di character substitution, ancestral state reconstruction is also straightforward. The posterior probability of a 400-state character combination can be represented as the product of individual posterior probabilities of 20-state characters in a similar way to (41). Then, the reconstructed 400-state residue is simply a combination of 20-state reconstructed ancestral AA and 3Di residues, where 20-state ancestral reconstruction is conventional (Yang et al. 1995; Pupko et al. 2000).

### Type-P model and partition analysis

Two-partition analysis is often adopted in the phylogenetic investigation of AA and 3Di sequences (Puente-Lelievre et al. 2023). In one partition, a 20-state AA model is adopted and in the other partition, a 20-state 3Di model is adopted. The two partitions have an identical tree topology with different branch lengths. Typically, branch lengths of the other partition are proportional to those of the first partition, which is often referred to as the ‘linked branch length (LBL)’ option (Lanfear et al. 2012; Seo and Thorne 2018). Only one proportionality parameter is estimated in the second partition instead of individual branch lengths. On the other hand, both partitions may have independent sets of branch lengths, which is referred to as the ‘unlinked branch length (UBL)’ option. The right-hand side of (33) is identical to the likelihood of two-partition analysis where the UBL option is adopted. Due to this analogy, we named the model of (27) as Type-P, where “P” implies ‘partition’. That is, conventional two-partition analysis of AA and 3Di sequences (Puente-Lelievre et al. 2023) can be regarded as an analysis with our Type-P model. The LBL option can also be implemented with the Type-P model via adjusting ***ρ*** and ***η***.

We note that the Type-P model has similar aspects to codon models. In a 61-state codon model, the *ω* parameter of the rate matrix (Goldman and Yang 1994) represents relative occurrence of nonsynonymous substitution with respect to synonymous substitution. In the 400-state Type-P model, the *η*/*ρ* ratio represents relative occurrence of 3Di substitution with respect to AA substitution. Type-G, -A and -B models also can infer relative occurrence of two types of substitutions. However, these models are very computationally intensive and the Type-P model may be a practical choice for 400-state data analysis.

Due to the analogy between the Type-P model and codon models, many investigation schemes for the *ω* parameter of a codon model can be equally applied to the Type-P model. For example, the likelihood of (33) is analogous to a ‘branch model’ of *ω* where each branch has its own *ω* parameter. As *ω* is constrained to differ in some lineages and some sites (e.g., Yang and Nielsen 1998) to effectively detect positive selection, we can constrain ***ρ*** and ***η*** vectors so that their entries differ for some lineages and sites to detect variation of structural and sequence changes of protein. Furthermore, various prior distributions for ***ρ*** and ***η*** can be considered for Bayesian investigation as in the case of *ω* in a codon model. Whereas *ω* = 1 is a good standard to detect deviation from neutral evolution, there is no important standard for the *η*/*ρ* ratio. However, investigating how that ratio changes over time will provide important information for protein evolution. When a codon model is adopted for Bayesian divergence time estimation (Seo et al. 2004), we can investigate how nonsynonymous and synonymous amounts change over a chronological time axis. Our Type-P model also can be combined with Bayesian time estimation and can investigate the changing pattern of protein structure and sequences over chronological times.

### Extension of the 400-state model

In our current work, 20-state AA characters and 20-state 3Di characters are combined into 400-state characters. We can extend this combining scheme to the case where sequence data are provided with codon states (e.g., 61 states for the standard codon table). Then, we need to consider 1220-state characters (=61 × 20) by combining codon states and 3Di states. Our theory for Type-A, -B and -P models is equally applicable to the 1220-state models and modification of analytic formulae (15, 23, 30) is straightforward. A 20-state AA model can be incorporated into a 61-state codon model using our previous theory (Seo and Thorne 2025). Then, the 1220-state model becomes a general model nesting both 20-state AA and 3Di models and containing codon states. Via calculating proper SK-P0-like factors, these models can be compared in the same dimension of a 1220-state space.

### Further improvement of the Type-P model

We further describe some mathematical aspects of our new models. These aspects may not be so practical for real data analysis. However, they are not trivial and it may be worthwhile to mention them. Under some circumstances, there may be a potential advantage in calculation.

Let us consider the transition rates modified from the Type-P model,

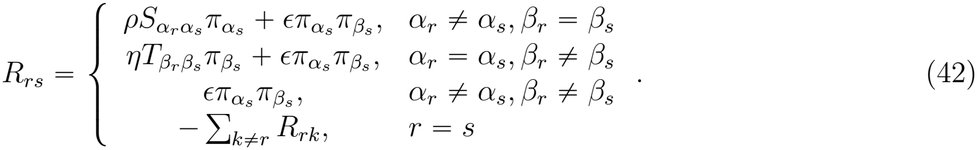

where a common substitution rate 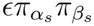 is added to all off-diagonal entries. In this case, the rate matrix can be separated into a rate matrix of the Type-P model (denoted as **R**) and a rate matrix containing only 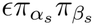 (denoted as **E**). Then, the two matrices **R** and **E** commute (i.e., **RE** = **ER**) and therefore the transition probability matrix is the product of individual transition probability matrices. As a result, we derive the following transition probabilities among 400-state characters,

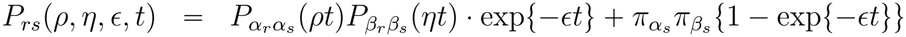

Owing to the analytic formula, we do not need to recalculate eigenvectors and eigenvalues for updated *ϵ, ρ* and *η* parameters. However, in contrast to the Type-P model, a simple relationship such as (33) is not available and a 400-state pruning algorithm should be utilized. The interpretation of *t* should be done carefully. The rate matrix of (42) should be normalized so that *t* can be interpreted as the number of changes of 400 states – (3Di, AA) character combination. Although practicality and applicability of this modified Type-P model are unclear now, we simply describe its mathematical property concerning the analytic formula.

## RESULTS and DISCUSSION

### Empirical frequencies of 400 states

Type-G, -A, and -B models require specification of 400-state frequencies *π*_*s*_’s in determining rate matrices of (6, 7, 19). The 20-state frequencies for the Type-P model can be derived from the given 20-state models or from the marginalization of 400-state frequencies as in (5). Although empirical frequencies obtained from the data being analyzed can greatly improve likelihood scores (Cao et al. 1994), they may be substantially different from true frequencies especially when character dimension is high and sequences are short. We therefore derived 400-state frequencies from a large dataset.

To derive the 400-state frequencies, we used the ProstT5 (Heinzinger et al. 2023) training dataset. From the *Rostlab/ProstT5Dataset* folder on Hugging Face (https://huggingface.co), we downloaded 131 training parquet shards (train-00000-of-00131 to train-00130-of-00131; revision # a35fbb7dc26c2e00225098b55153044d76ebff4e). These parquet shards contain approximately 17.1 million paired AA and 3Di sequences, comprising a total of 4,061,386,745 (3Di, AA) character pairs. We refer to this collection of approximately 4061 million doublets as the D4061M dataset. By counting doublets, we derived stationary frequencies of 400 states. Fig 1 shows how approximately 4 billion doublets are distributed among 400 cells.

**Figure 1:**
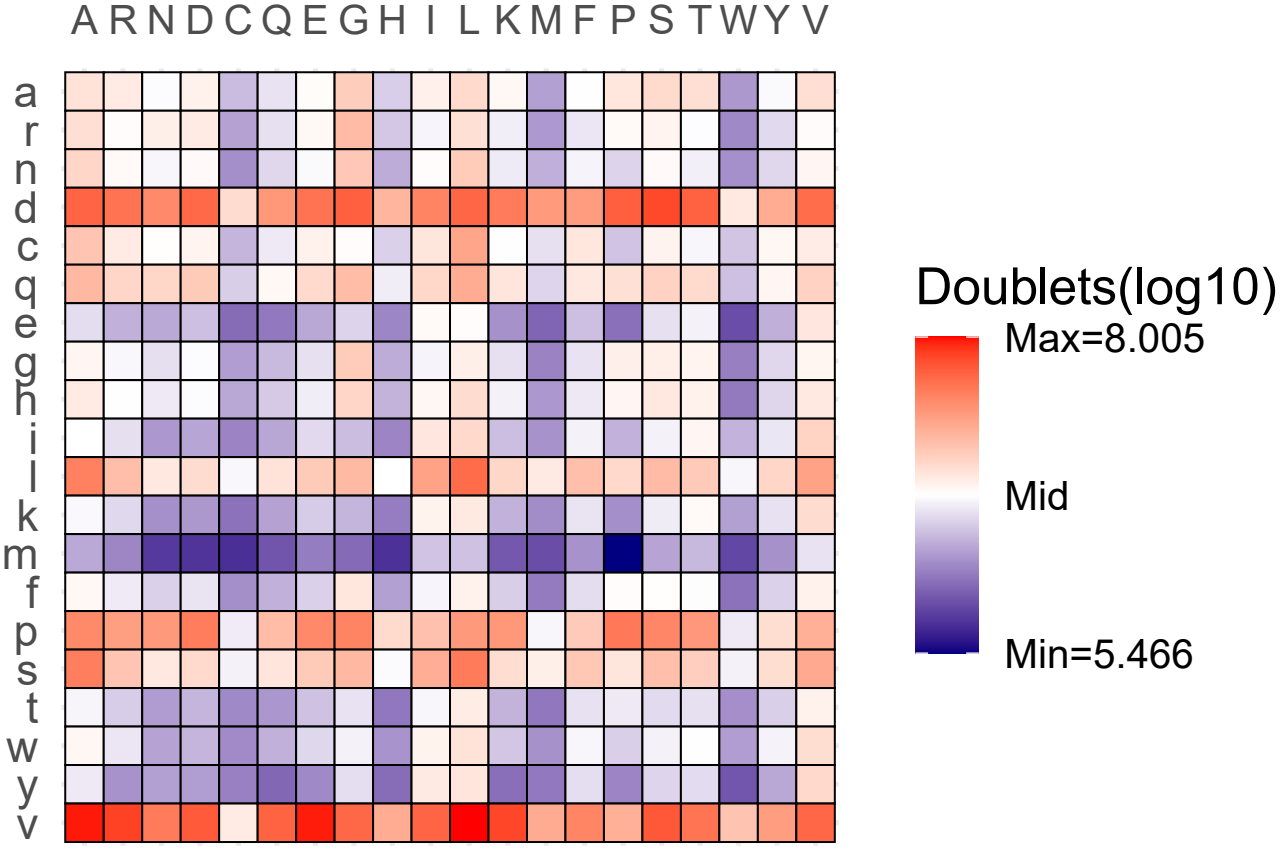
Logarithm of doublet counts of the D4061M dataset. Upper-case and lower-case letters represent 20 AA and 3Di characters respectively.

Using (5), we calculated marginal stationary frequencies of 20-state AA and 3Di characters and then examined how *π*_*r*_ is different from the product of two marginalized frequencies 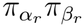. Fig 2 shows 400 standardized residuals of the independence test in each cell. Let us denote *O*_*ij*_ and *E*_*ij*_ as observed and expected counts in the (*i, j*) cell and *p*_*i*_ and *p*_*j*_ as marginalized probabilities of the *i*-th row and *j*-th column respectively. Then, the standardized residual is defined as 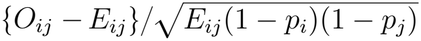. A large absolute value of a standardized residual indicates a substantial departure from the expectation under independence. The null hypothesis of independence was strongly rejected (*p* ≪ 10^−3^) and each cell observation (*O*_*ij*_) is significantly different from the expected value (*E*_*ij*_).

**Figure 2:**
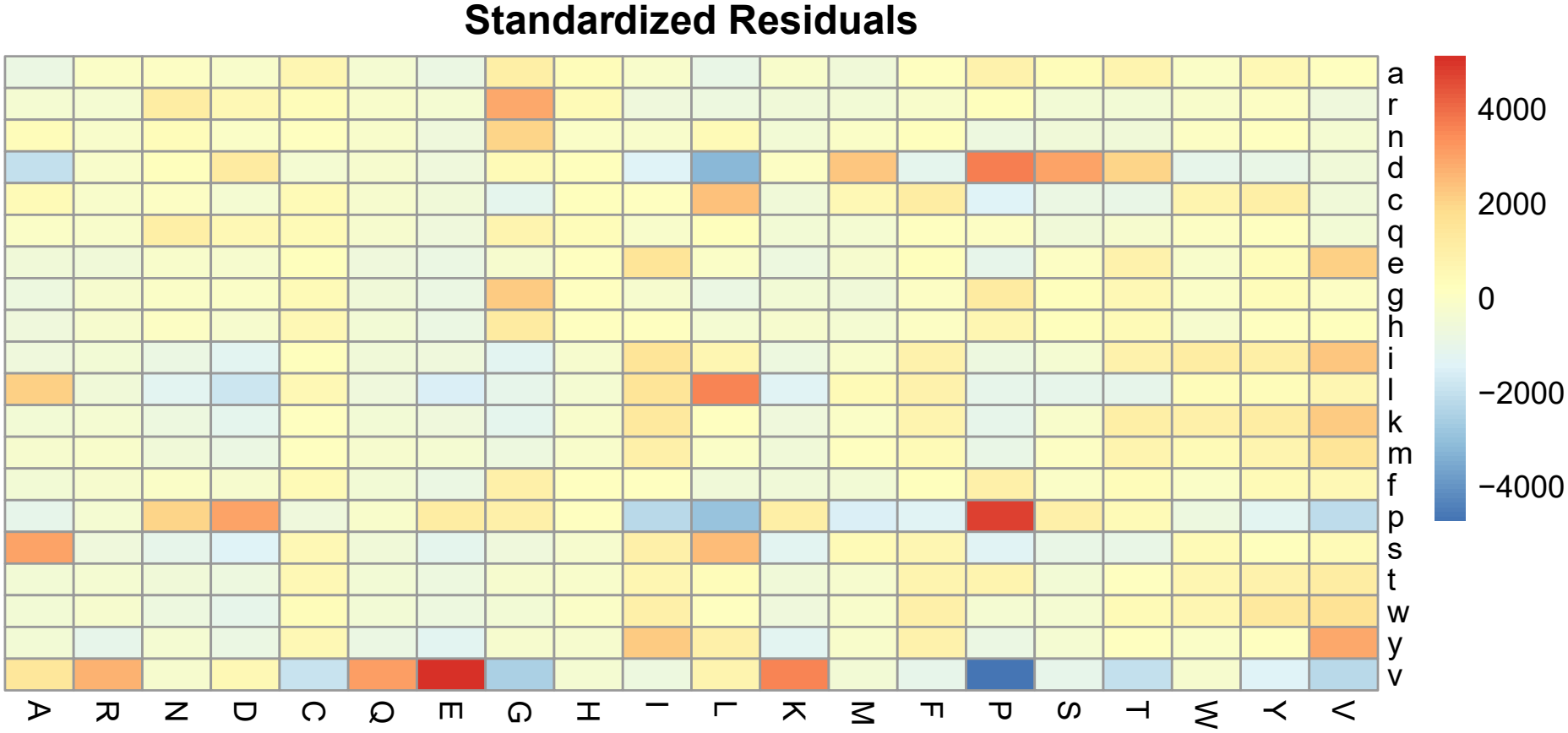
Heatmap of standardized residuals of the independence test. D4061M data were used for counts in 400 cells.

A significant discrepancy between *π*_*r*_ and 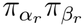 is a disadvantage of the Type-P model because the Type-P model implicitly assumes equality. However, owing to fast computation and equivalence to the 20-state partition analysis, the Type-P model permits additional free parameters for branch length, whose advantage dominates the disadvantage. See likelihood score comparison in the next subsection.

### Analysis of 13 orthologs

We analyzed aligned sequence data of AA and 3Di characters edited by Kim et al. (2025). Kim et al. developed a pipeline to identify orthologous core genes which can be used for phylogenetic analysis. They obtained 13 single-copy orthologous AA sequences from diverse taxa covering bacteria, archaea, and eukarya. Then, they reconstructed 3Di sequences corresponding to the aligned AA sequences using ProstT5 (Heinzinger et al. 2023). By combining AA and 3Di characters at each site, we composed 400-state sequence data and applied our new substitution models of 400-state characters.

Table 1 summarizes basic information for 13 orthologs (#2 – # 14) and their concatenated data (# 1). The length of concatenated sequences (# 1) is less than the sum of the lengths of all 13 orthologs because Kim et al. removed gappy columns after they combined individual genes. Except for data set # 1, all data sets have unobserved 400-state characters (see the column of ‘# zero *π*_*s*_’). This zero-frequency issue is more severe when sequence length is short. For example, the shortest A0A811ZT41 data set has 127 zero frequencies, and its doublet distribution is quite different from the concatenated one (data not shown). Many zero-frequency observations prompt us to favour utilizing the D4061M dataset rather than adopting empirical frequencies from the data being analyzed.

**Table 1:** Basic information for concatenated data (# 1) and 13 orthologs (# 2 – 14) of Kim et al.’s (2025) study.

| # | Gene ID | # taxa | length | gap(%) | # zero *π<sub>s</sub>* |
|---|---|---|---|---|---|
| 1 | Concatenation | 166 | 4489 | 22.5 | 0 |
| 2 | A0A918WN48 | 139 | 1890 | 51.9 | 1 |
| 3 | A0A2S8SQG3 | 147 | 1609 | 56.0 | 1 |
| 4 | A0A250X2L9 | 138 | 1119 | 51.7 | 8 |
| 5 | A0A8K0XC75 | 145 | 831 | 45.1 | 81 |
| 6 | A0A9D3NI02 | 144 | 821 | 46.9 | 18 |
| 7 | A0A6I6EN72 | 136 | 364 | 35.0 | 43 |
| 8 | Q0BYC9 | 144 | 330 | 44.1 | 65 |
| 9 | A0A811YLJ7 | 145 | 295 | 22.9 | 32 |
| 10 | A0A196SAG3 | 140 | 268 | 44.4 | 123 |
| 11 | A0A9Q1BBL0 | 140 | 252 | 28.8 | 45 |
| 12 | A0A8J2WDH5 | 143 | 226 | 39.8 | 66 |
| 13 | B8BRS9 | 138 | 225 | 34.8 | 49 |
| 14 | A0A811ZT41 | 139 | 209 | 35.7 | 127 |

We estimated parameters of the Type-G models for 14 data sets as shown in Table 2. For 13 orthologs, we adopted the ML tree topologies estimated by Kim et al. For the concatenated data, we used the ML tree topology which was estimated with a two-partition analysis of AA and 3Di sequences. As the stationary frequencies of 400 states, we adopted D4061M frequencies. In the application of the Type-G model, we set *ρ* = 1 and estimated the *η* parameter. All 14 *η* estimates are less than one, which is consistent with the widely accepted fact that structural change is generally slower than sequence change. All *ϵ*_1_ and *ϵ*_2_ estimates are quite small. This implies that simultaneous and instantaneous substitution of 3Di and AA characters is relatively uncommon. This partially supports the justification of utilizing the Type-P model where the simultaneous and instantaneous rate is zero. Assigning zero rates for simultaneous change would be a demerit of the Type-P model in terms of model fit. However, fast computation of the Type-P model resulting from zero assignment would dominate this demerit.

**Table 2:**
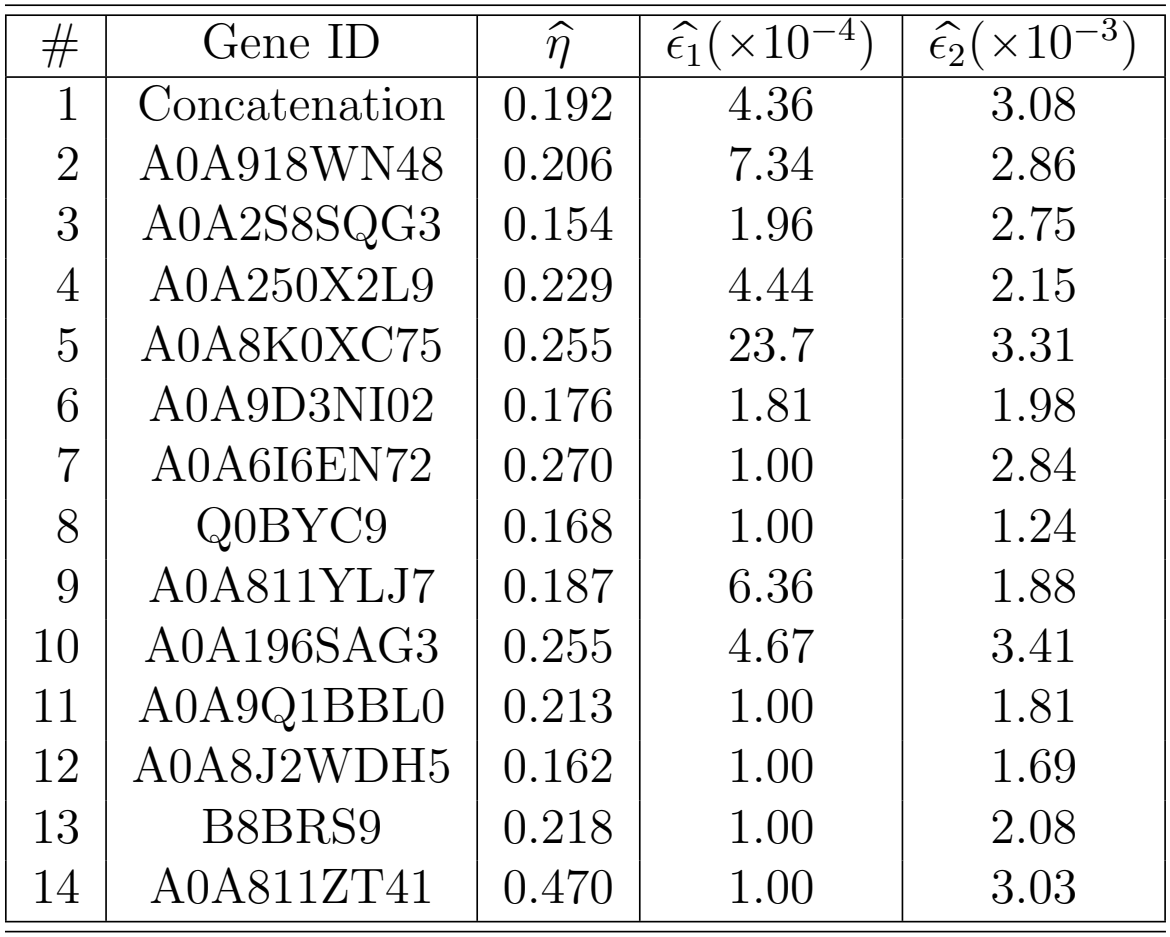
Analysis results of the Type-G model of (6) with *ρ* = 1; *ϵ*_1_ = 1.0 × 10^−4^ is the lower bound for ML optimization.

| # | Gene ID | $\widehat{\eta}$ | $\widehat{\epsilon_1}(\times 10^{-4})$ | $\widehat{\epsilon_2}(\times 10^{-3})$ |
|---|---|---|---|---|
| 1 | Concatenation | 0.192 | 4.36 | 3.08 |
| 2 | A0A918WN48 | 0.206 | 7.34 | 2.86 |
| 3 | A0A2S8SQG3 | 0.154 | 1.96 | 2.75 |
| 4 | A0A250X2L9 | 0.229 | 4.44 | 2.15 |
| 5 | A0A8K0XC75 | 0.255 | 23.7 | 3.31 |
| 6 | A0A9D3NI02 | 0.176 | 1.81 | 1.98 |
| 7 | A0A6I6EN72 | 0.270 | 1.00 | 2.84 |
| 8 | Q0BYC9 | 0.168 | 1.00 | 1.24 |
| 9 | A0A811YLJ7 | 0.187 | 6.36 | 1.88 |
| 10 | A0A196SAG3 | 0.255 | 4.67 | 3.41 |
| 11 | A0A9Q1BBL0 | 0.213 | 1.00 | 1.81 |
| 12 | A0A8J2WDH5 | 0.162 | 1.00 | 1.69 |
| 13 | B8BRS9 | 0.218 | 1.00 | 2.08 |
| 14 | A0A811ZT41 | 0.470 | 1.00 | 3.03 |

Table 3 shows the results of a quantitative comparison of our new 400-state models for four long data sets of Table 2 (datasets # 1 – # 4). We applied 5 models. Type-G is the model of (6). Type-A+D is the model of (7, 16) where diagonal block matrices have their own *ρ* parameters (‘D’ implies ‘Diagonal’). Type-B+D is the model of (19, 24) where diagonal block matrices have their own *η* parameters. Type-P+GE and Type-P+LE are the models of (27) where each branch has a common or its own *η* parameter respectively (‘GE’ and ‘LE’ imply ‘global eta’ or ‘local eta’ respectively). Note that Type-P+GE and Type-P+LE correspond to conventional partition analysis with the LBL and UBL options respectively (see THEORY section). In the four models of Type-G, Type-A+D, Type-B+D and Type-P+GE, RHAS was assumed for branch length *t*. In the Type-P+LE model, RHAS was assumed for both ***ρ*** and ***η***. Discrete gamma distributions with 4 categories were assumed for RHAS (Yang 1994).

**Table 3:** Log-likelihood scores under various 400-state models.

| Index # | Data Name | Model | LnL | # param | AIC |
|---|---|---|---|---|---|
| 1 | Concatenation | Type-G | -1146949.16 | 4+329 | 2294564.32 |
|  |  | Type-A + D | -1167831.26 | 21+329 | 2336362.52 |
|  |  | Type-B + D | -1460717.48 | 21+329 | 2922134.96 |
|  |  | Type-P + GE | -1150311.22 | 2+329 | 2301284.44 |
|  |  | Type-P + LE | -1117047.77 | 2+658 | 2235415.54 |
| 2 | A0A918WN48 | Type-G | -291506.31 | 4+275 | 583570.62 |
|  |  | Type-A + D | -296748.09 | 21+275 | 594088.18 |
|  |  | Type-B + D | -363832.06 | 21+275 | 728256.12 |
|  |  | Type-P + GE | -293730.82 | 2+275 | 588015.64 |
|  |  | Type-P + LE | -285822.07 | 2+550 | 572748.13 |
| 3 | A0A2S8SQG3 | Type-G | -267709.97 | 4+291 | 536009.94 |
|  |  | Type-A + D | -270589.01 | 21+291 | 541802.02 |
|  |  | Type-B + D | -344412.69 | 21+291 | 689449.38 |
|  |  | Type-P + GE | -268429.69 | 2+291 | 537445.37 |
|  |  | Type-P + LE | -261974.61 | 2+582 | 525117.22 |
| 4 | A0A250X2L9 | Type-G | -140088.55 | 4+273 | 280731.09 |
|  |  | Type-A + D | -143579.34 | 21+273 | 287746.68 |
|  |  | Type-B + D | -174386.16 | 21+273 | 349360.32 |
|  |  | Type-P + GE | -141305.29 | 2+273 | 283160.57 |
|  |  | Type-P + LE | -135833.51 | 2+546 | 272763.02 |

In all four cases of Table 3, the Type-P+LE model is superior to the other models. Type-P+GE is worse than the Type-G model because of its allocation of zero rates to simultaneous substitution of AA and 3Di characters during infinitesimal time. However, this disadvantage is outweighed by the advantages of realistic assumptions of allowing an individual *η* parameter in each branch. The Type-A+D model is better than the Type-B+D model. Both models assign non-zero rates for simultaneous substitution. Because the Type-B+D model assigns greater rates for simultaneous substitution, it is worse than the Type-A+D model. Although both Type-A and Type-B models are poorly fitted to the sequence data, they provide some information for the relative speed of AA change and 3Di change. Figs 3 and 4 show diagonal 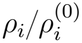 and 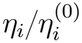 parameter estimates in (16, 17, 24, 25) for datasets # 1 – 4 of Table 3. Three genes (# 2–4) except the concatenated one (# 1) are independent datasets. However, patterns of relative speed of AA change (Fig 3) and 3Di change (Fig 4) appear to be consistent, and we note that AA characters and 3Di characters may be fast-evolving when sites are occupied by some 3Di and AA characters respectively.

**Figure 3:**
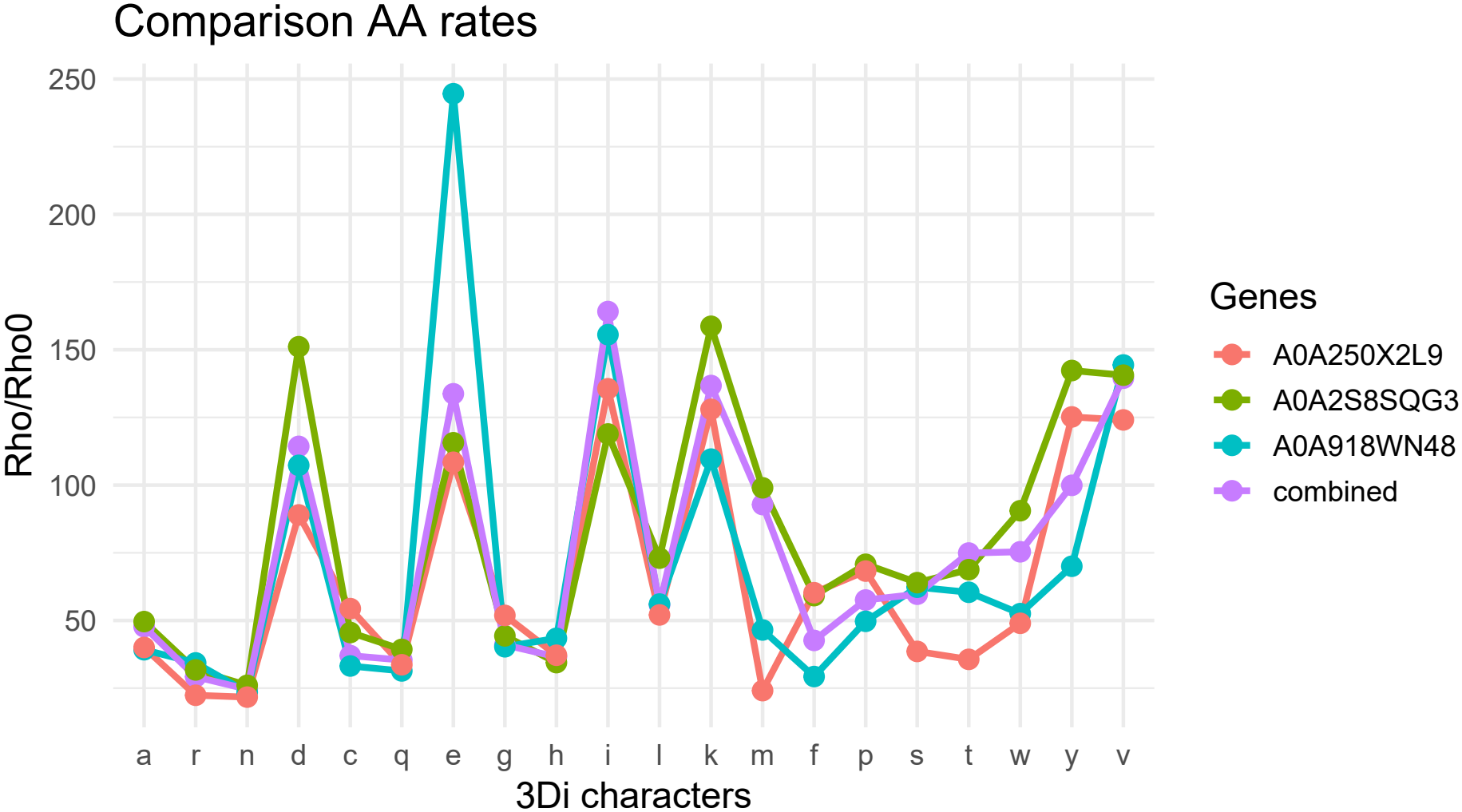
Analysis of Kim et al.’s data with the Type-A+D model. When the sites are occupied by 3Di characters {*d, e, i, k, y, v*} (x-axis), AA change rates 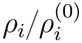 (on the y-axis) are relatively high.

**Figure 4:**
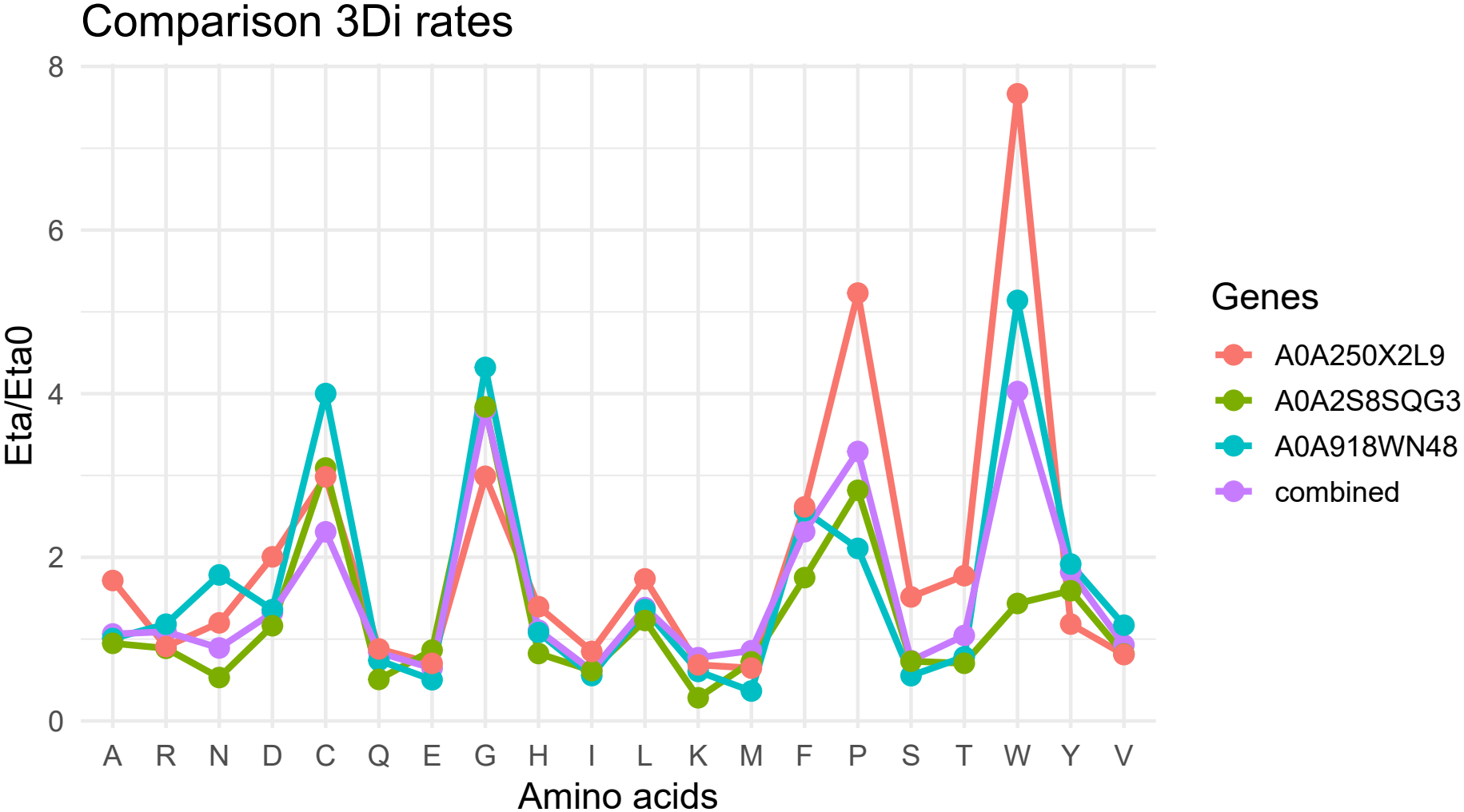
Analysis of Kim et al.’s data with the Type-B+D model. When the sites are occupied by AA characters {*C, G, P, W* } (x-axis), 3Di change rates 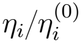 (on the y-axis) are relatively high.

Table 4 shows a model comparison where some of the 20-state frequencies are selected via (36) and optimized with the Type-P model. We note that the order given by (36) is not strictly congruent with the capability of improving the likelihood score. For example, ML optimization with selected 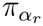 or 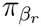 of first priority does not necessarily improve the likelihood score more than that of the second priority. However, we note there exists an apparent correlation between the order of (36) and the likelihood score improvement. The log-likelihood score with the F10 option (optimizing 10 frequency parameters of high priority) is apparently greater than that with the F10* option (optimizing 10 frequency parameters of low priority) in Table 4.

**Table 4:** Log-likelihood scores under Type-P+LE with additional frequency optimization. ‘X’ of the ‘FX’ tag implies that the ‘X’ highest-priority frequencies were selected with (36) from the two sets of 20-state frequencies followed by ML optimization. ‘X’ of the FX* tag implies that the ‘X’ lowest-priority frequencies were selected.

| Index # | Data Name | Model | LnL | # param | AIC |
|---|---|---|---|---|---|
| 1 | Concatenation | Type-P+LE+F10 | -1114623.66 | 12+658 | 2230587.32 |
|  |  | Type-P+LE+F10* | -1116435.86 | 12+658 | 2234211.72 |
|  |  | Type-P+LE+F20 | -1113801.05 | 22+658 | 2228962.10 |
|  |  | Type-P+LE+F30 | -1112746.71 | 32+658 | 2226873.42 |
|  |  | Type-P+LE+F38 | -1112634.97 | 40+658 | 2226665.94 |
| 2 | A0A918WN48 | Type-P+LE+F10 | -284947.06 | 12+550 | 571018.12 |
|  |  | Type-P+LE+F10* | -285478.49 | 12+550 | 572080.98 |
| 3 | A0A2S8SQG3 | Type-P+LE+F10 | -261360.02 | 12+582 | 523908.03 |
|  |  | Type-P+LE+F10* | -261584.81 | 12+582 | 524357.62 |
| 4 | A0A250X2L9 | Type-P+LE+F10 | -135706.30 | 12+546 | 272528.60 |
|  |  | Type-P+LE+F10* | -135727.72 | 12+546 | 272571.45 |

Table 5 shows a comparison of a 20-state AA model and a 3Di model for datasets # 1 – 4. Logarithms of the right-hand sides of (37, 38) are shown in the table. The log-likelihood of the 3Di model is substantially greater than that of the AA model, but direct comparison of log-likelihoods is not appropriate because of the different input data. With proper consideration of the SK-P0-like factor, the 3Di model is better than the AA model in all 4 datasets.

**Table 5:**
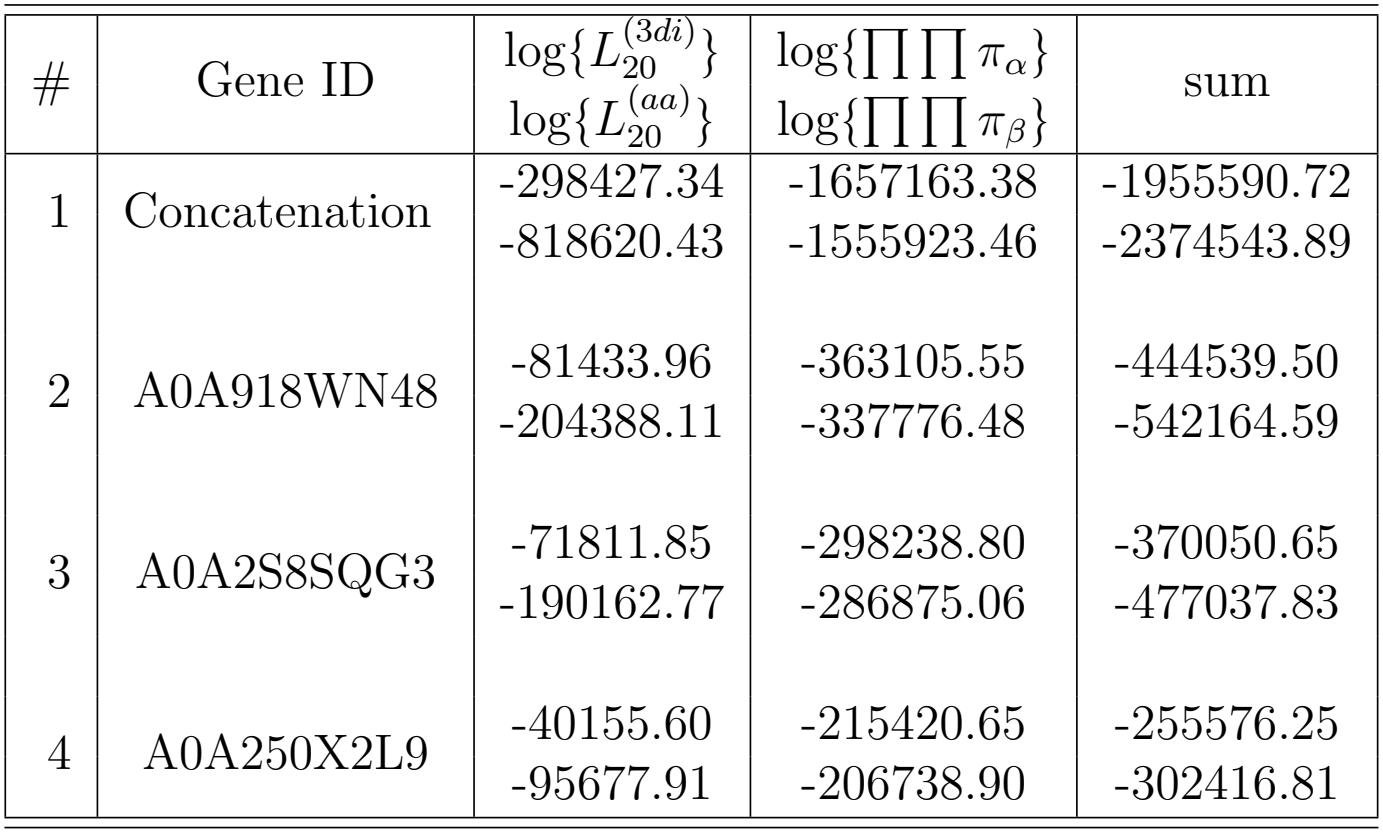
Comparison of a 20-state AA model and a 3Di model. 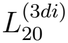 represents 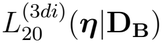 of (37) and 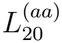 represents 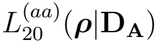 of (38).

| # | Gene ID | log{*L*<sub>20</sub><sup>(3*di*)</sup>} | log{∏ ∏ *π*<sub>*α*</sub>} | sum |
|  |  | log{*L*<sub>20</sub><sup>(*aa*)</sup>} | log{∏ ∏ *π*<sub>*β*</sub>} |  |
|---|---|---|---|---|
| 1 | Concatenation | -298427.34 | -1657163.38 | -1955590.72 |
|  |  | -818620.43 | -1555923.46 | -2374543.89 |
| 2 | A0A918WN48 | -81433.96 | -363105.55 | -444539.50 |
|  |  | -204388.11 | -337776.48 | -542164.59 |
| 3 | A0A2S8SQG3 | -71811.85 | -298238.80 | -370050.65 |
|  |  | -190162.77 | -286875.06 | -477037.83 |
| 4 | A0A250X2L9 | -40155.60 | -215420.65 | -255576.25 |
|  |  | -95677.91 | -206738.90 | -302416.81 |

### Analysis of mammalian mitochondrial sequences

We analyzed 12 protein sequences obtained from 69 mammalian mitochondria (Nikaido et al. 2003; Seo and Kishino 2009). This data set was analyzed by Seo and Thorne (2025) for comparison of various 61-state codon models. We translated codon sequences to AA sequences and converted them to 3Di sequences using ProstT5 (Heinzinger et al. 2023). Twelve AA sequences and twelve 3Di sequences are concatenated into two sequences whose lengths are 3705 residues each. At each site, the combination of AA and 3Di states was regarded as a 400-state character and Type-P models were applied.

We analyzed sequence data using 10 tree topologies which were slightly modified from those of Nikaido et al. (2003). Nikaido et al.’s original tree topologies contain some multifurcating nodes, which are relatively far from competing parts of 10 topologies and were adjusted to bifurcating ones for subsequent analyses (Seo and Kishino 2009; Seo and Thorne 2025). In our studies, we adopted bifurcating tree topologies. Whereas the sequence length of concatenated sequences is 3392 in Nikaido et al.’s analysis, it is 3705 in our analysis. The 20-state mtREV model (Adachi and Hasegawa 1996) and the Q.3Di.GH.LLM model (Garg and Hochberg 2025) were adopted for the analysis of AA and 3Di sequences respectively. 20-state frequencies were from the given 20-state models. Although our comparison of tree topologies is not strictly the same as Nikaido et al.’s, our main result is not much different from theirs and is within the range of stochastic variation. Rather than focusing on phylogenetic relationships among mammals, we place our focus on the statistical properties of our new 400-state models and model comparison issues. Table 6 shows the result of the Shimodaira-Hasegawa test for 10 tree topologies, which was obtained using the Consel program (Shimodaira and Hasegawa 1999).

**Table 6:**
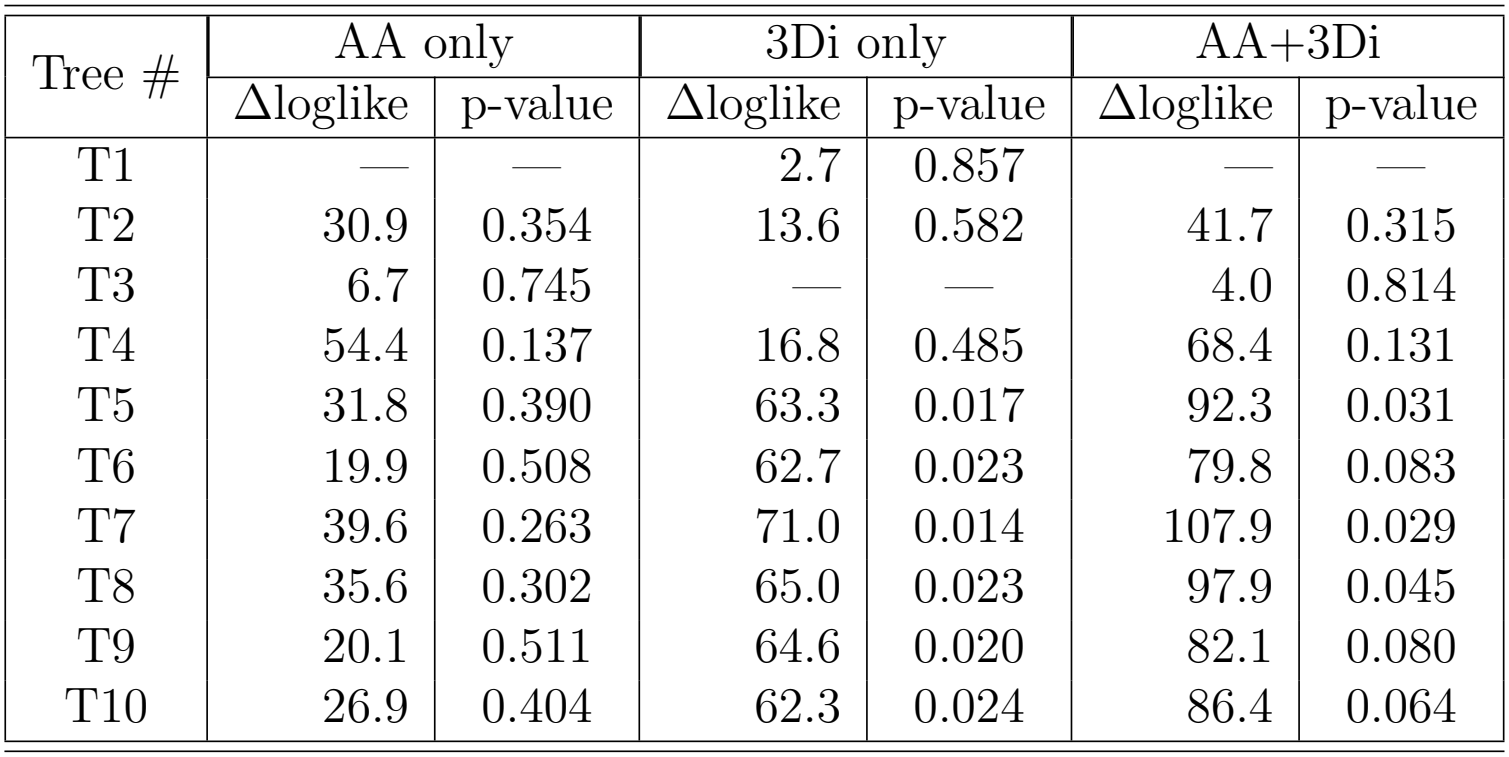
Shimodaira-Hasegawa test of mammalian proteins for 10 trees.

| Tree # | AA only |  | 3Di only |  | AA+3Di |  |
|  | Δloglike | p-value | Δloglike | p-value | Δloglike | p-value |
|---|---|---|---|---|---|---|
| T1 | — | — | 2.7 | 0.857 | — | — |
| T2 | 30.9 | 0.354 | 13.6 | 0.582 | 41.7 | 0.315 |
| T3 | 6.7 | 0.745 | — | — | 4.0 | 0.814 |
| T4 | 54.4 | 0.137 | 16.8 | 0.485 | 68.4 | 0.131 |
| T5 | 31.8 | 0.390 | 63.3 | 0.017 | 92.3 | 0.031 |
| T6 | 19.9 | 0.508 | 62.7 | 0.023 | 79.8 | 0.083 |
| T7 | 39.6 | 0.263 | 71.0 | 0.014 | 107.9 | 0.029 |
| T8 | 35.6 | 0.302 | 65.0 | 0.023 | 97.9 | 0.045 |
| T9 | 20.1 | 0.511 | 64.6 | 0.020 | 82.1 | 0.080 |
| T10 | 26.9 | 0.404 | 62.3 | 0.024 | 86.4 | 0.064 |

When all 69 taxa are included, the ML tree topology is Tree 4 in Nikaido et al.’s analysis, and the other 9 trees are not significantly worse than Tree 4. In our analysis, the ML phylogeny is Tree 1 when only AA sequences are considered. However, as in Nikaido et al.’s analysis, log-likelihood differences between Tree 1 and the other trees are not significant. In our analysis, when only 3Di sequences are used, Tree 3 is optimal and Trees 5–10 show rather significant differences because their p-values are less than 0.05. Differences among Trees 1 – 4 are relatively small and are not significant. When both AA and 3Di sequences are analyzed, both 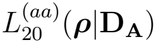 and 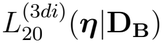 are considered as in (33). Tree 1 is the best topology and significance is rather diminished and is intermediate between those of AA-only and 3Di-only results.

The capability of 3Di sequences for discriminating tree topologies as shown in Table 6 should not be accepted as a general pattern. It is well known that mammalian mitochondria have evolved rapidly. A large amount of AA substitution may obscure tree discrimination more than slowly-evolving 3Di sequences. On the other hand, when proteins evolve slowly, there will be many short branch lengths derived from 3Di sequences due to a scarcity of substitution. Whether AA sequences or 3Di sequences are more capable of tree discrimination is quite data-specific and should be determined with caution.

### RHAS of mammalian COX1 sequences

Using the example of cytochrome oxidase I (COX1) sequence data, we show how binary RHAS can be a useful tool with the Type-P model. From 12 mammalian mitochondrial genes, we took only COX1 AA and 3Di sequences whose lengths are 516 residues each. We applied the Type-P model and assumed RHAS with *G*_1_ = *G*_2_ = 4 in (40). At each site, we estimated the posterior probability of the site belonging to one of 16 categories of (41), with the probabilities shown as bar plots in Fig 5. The prior probability of each site belonging to each category is 0.0625 (=1/16) because we assume all *p*_*r*_’s and *q*_*s*_’s are equal to 1/*G*_1_ and 1/*G*_2_ respectively in (39).

**Figure 5:**
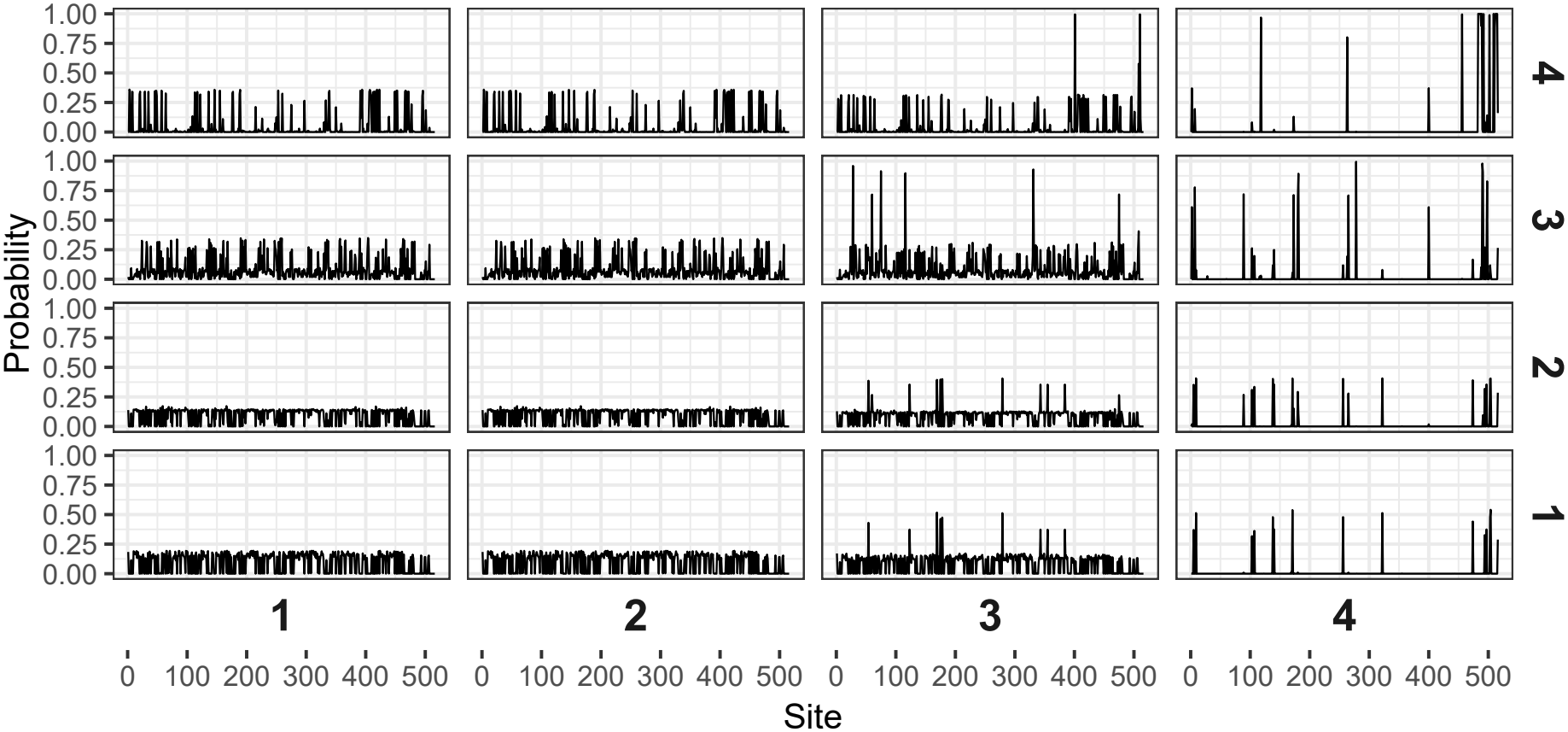
RHAS of mammalian COX1. X- and Y-coordinates of 16 panels represent the categories of *G*_1_ = 4 and *G*_2_ = 4 in (41). In each panel, the posterior probability of each site belonging to the category is represented by a bar plot.

It becomes easier to interpret the meaning of rate categories if *G*_1_ and *G*_2_ categories are merged into two categories respectively. In our example of COX1 data, 16 categories were grouped into four and posterior probabilities were summed up in the merged groups (Fig 6). The four upper-left panels of Fig 5 were merged into one upper-left panel of Fig 6. This merged category represents a slow 3Di rate and a high AA rate, which will be referred to by the (-/+) symbol. The other 3 panels of Fig 6 are obtained by merging four of the 16 categories in the upper-right, lower-left and lower-right corners. The prior probability of each merged category is 0.25. There are many sites with posterior probabilities that depart from 0.25 and concentrate near 1.0 or 0.0.

**Figure 6:**
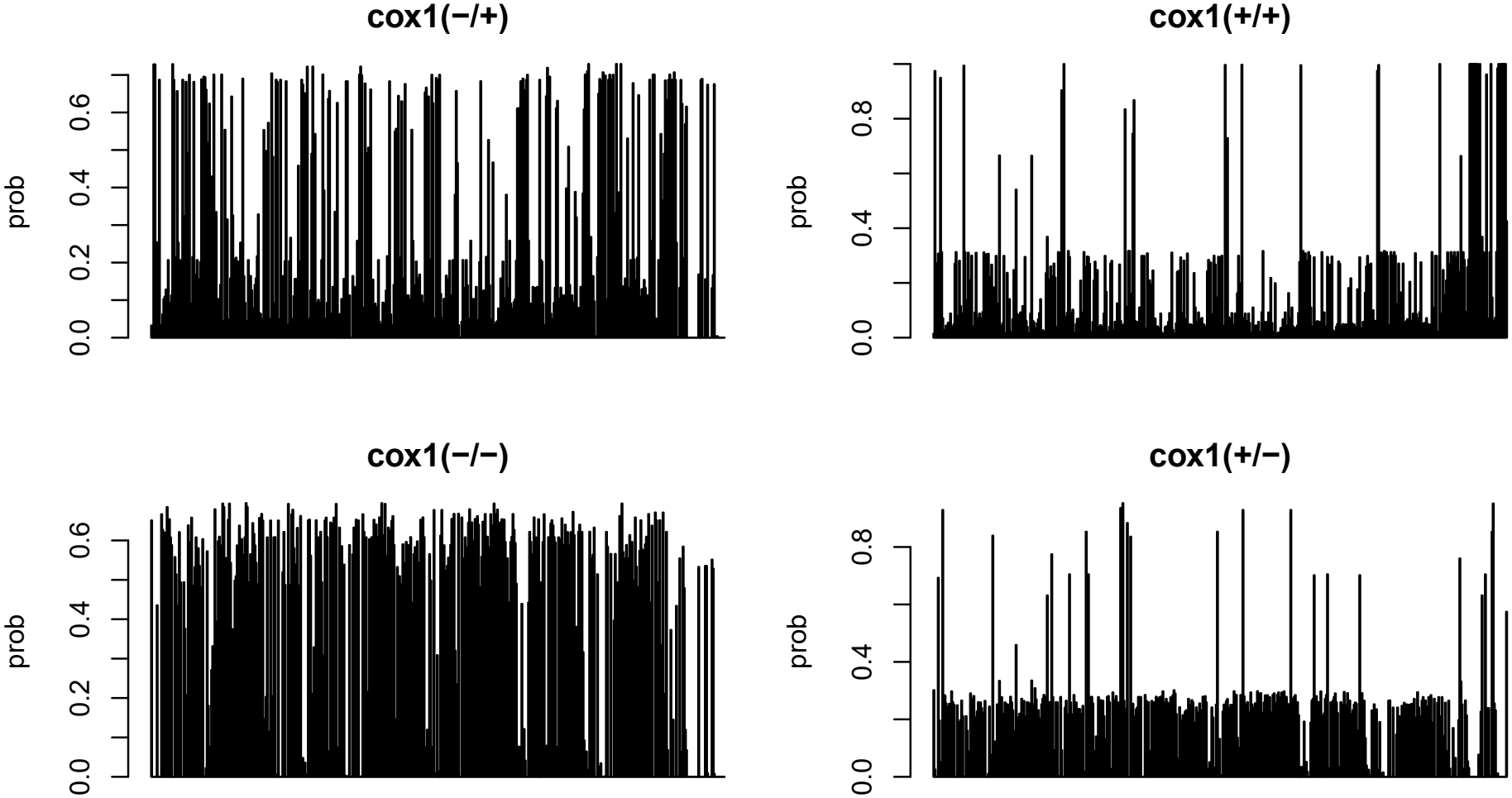
Posterior probabilities of COX1 sites belonging to 4 categories: (-/-), (-/+), (+/-) and (+/+), which is a merged version of Fig 5. The first sign represents a low (-) or high (+) rate of 3Di change and the second sign represents the same for AA change. Whereas the prior probabilities of the 4 categories are equal, 0.25 each, posterior probabilities are mostly concentrated on one of the categories. In each panel, the X-axis represents COX-1 sites (1–516) and the Y-axis represents probability.

We investigated how evolutionary rates of AA and 3Di characters are related to COX1 function. We obtained physical and functional features of human COX1 from UniProt (ID:P00395; The UniProt Consortium 2025). The features cover 513 sites. Due to the alignment with other sequences, the human COX1 sequence contains 3 gaps at the C-terminus. Within 516 sites, there are 11 binding sites (Fig 7). We calculated averages of posterior probabilities within 16 rate categories for two groups of binding and non-binding sites. In the left panel of Fig 7, the average posterior probabilities of AA and 3Di characters are higher in the lower-left categories where both evolutionary rates are low. Although average posterior probabilities are also high in lower-left categories for the non-binding domain (right panel of Fig 7), these values are mostly lower than those of binding sites, and categories corresponding to high AA and/or high 3Di change have greater averages instead. This implies that binding sites are more constrained during the evolution of AA sequence and 3Di structure than non-binding sites. The differences between the left and right panels of Fig 7 are shown in Fig 8.

**Figure 7:**
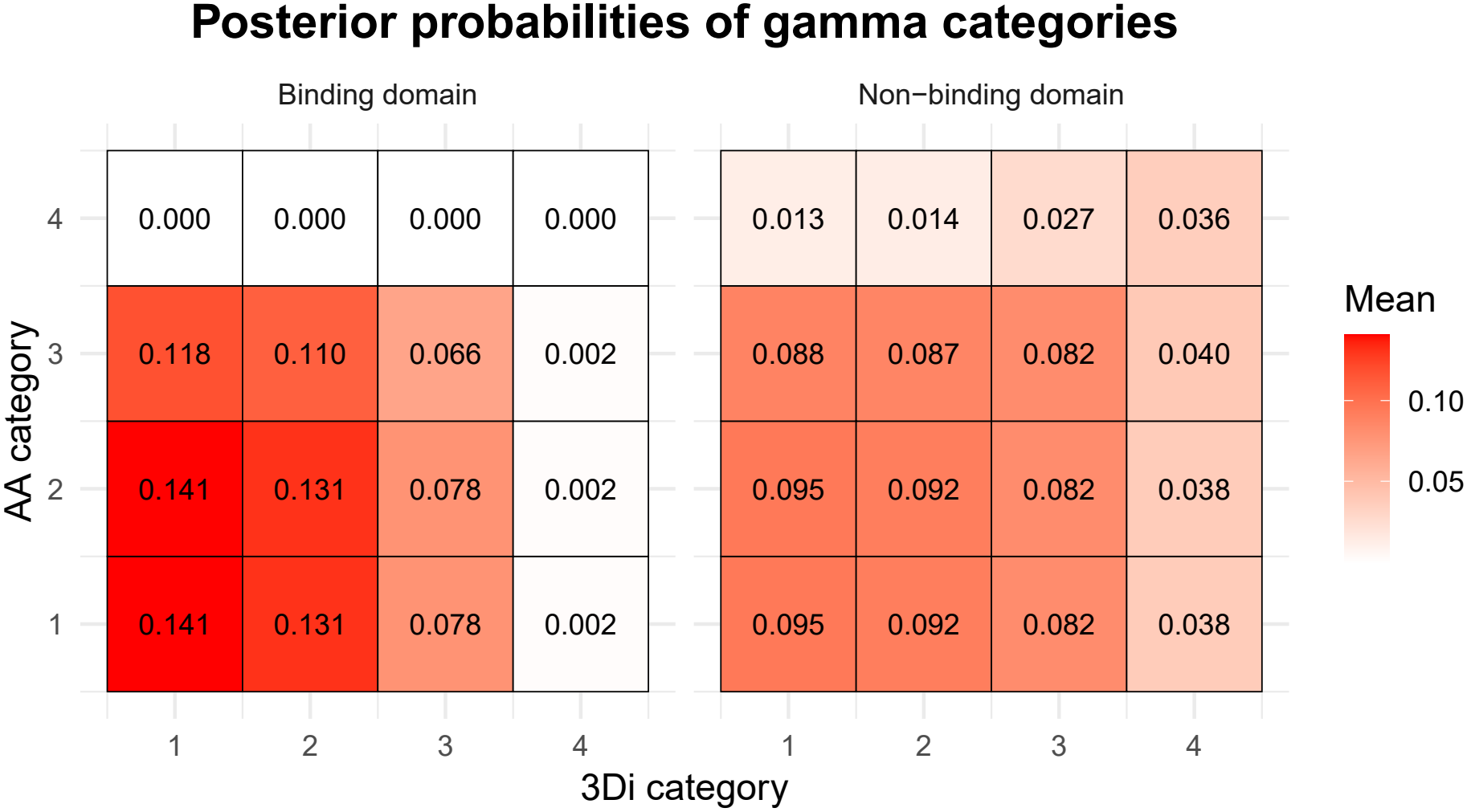
Averages of posterior probabilities over sites belonging to the binding domain (left panel) and non-binding domains (right panel) of COX1. There are eleven binding sites in human COX1: *{*40,45,61,240,244,290,291,368,369,376,378*}*

**Figure 8:**
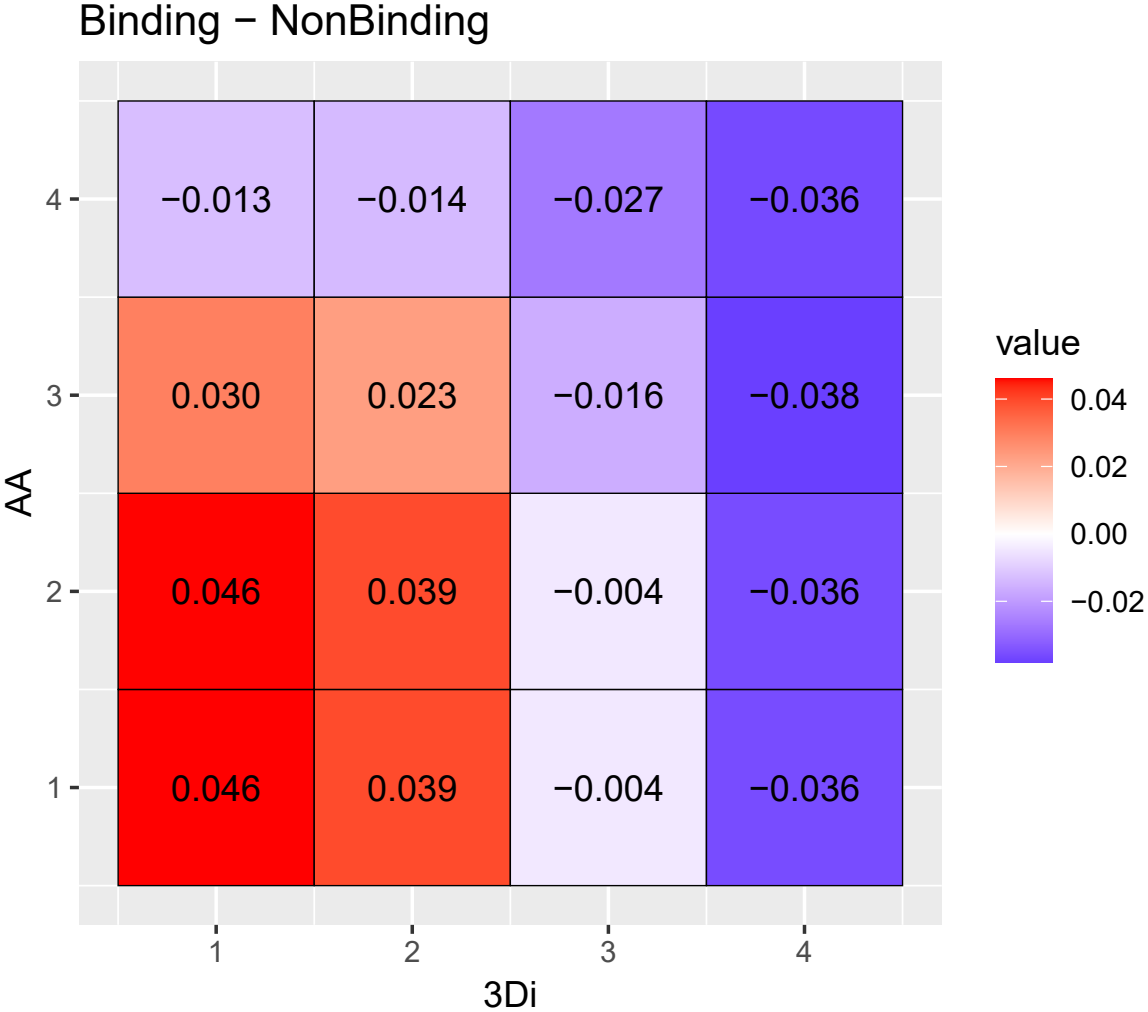
The difference between the left and right panels of Fig 7

In a similar way to Figs 7 – 8, we also compared two groups of transmembrane domain and topological (=non-transmembrane) domain in Figs 9 – 10. There are 177 and 339 sites in topological and transmembrane domains respectively. It is notable that the (4,4) category in the left panel of Fig 9 has a higher average (0.096) than the other categories, which implies AA and 3Di changes have been relaxed for this domain during evolution. Because the transmembrane domain is more relevant to the stability of structure, its change may have been more constrained than that of the topological domain, which can be inferred by higher averages in lower-left categories in the right panel of Fig 9.

**Figure 9:**
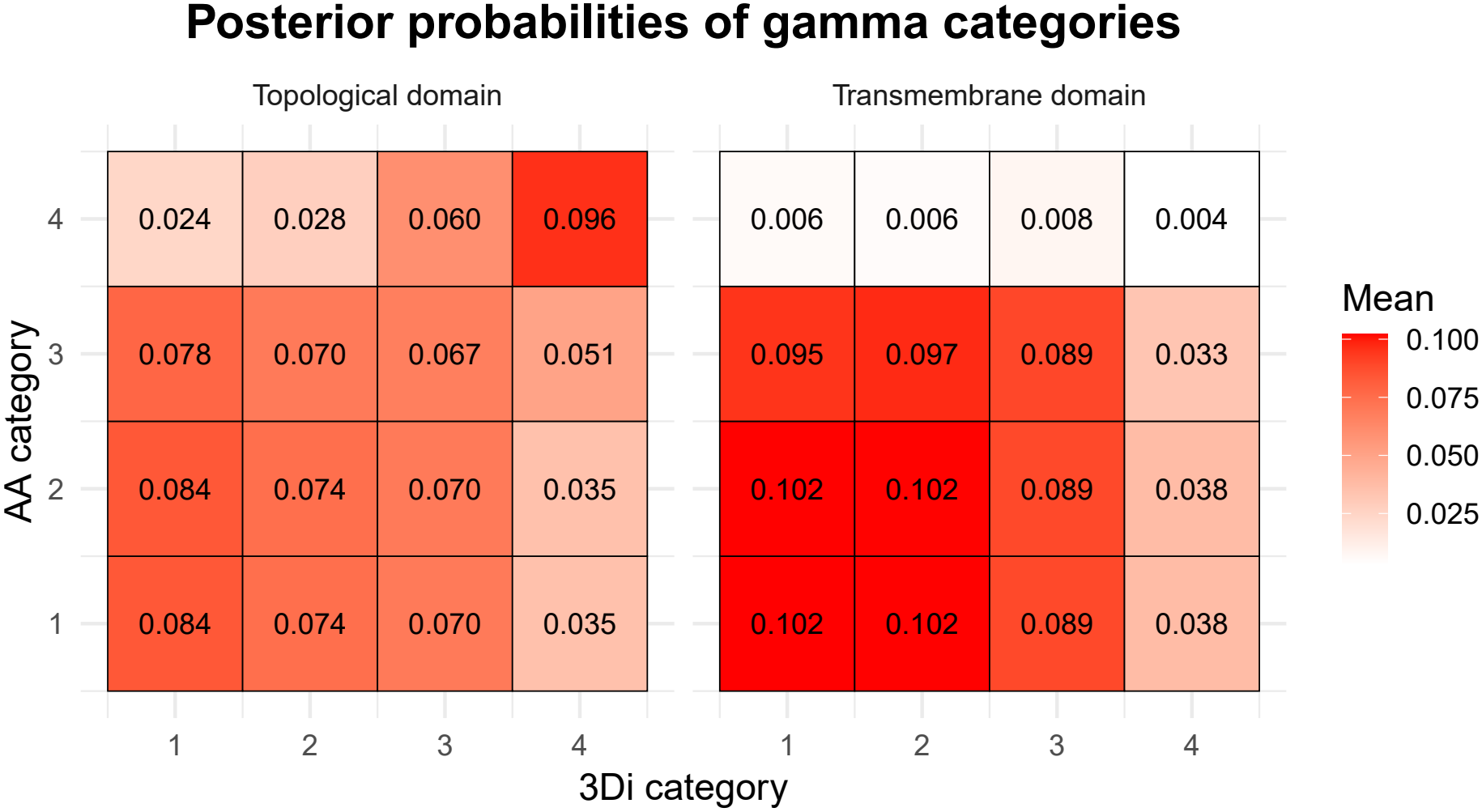
Averages of posterior probabilities over sites belonging to topological (177 sites; left panel) and transmembrane domains (339 sites; right panel) of COX1.

**Figure 10:**
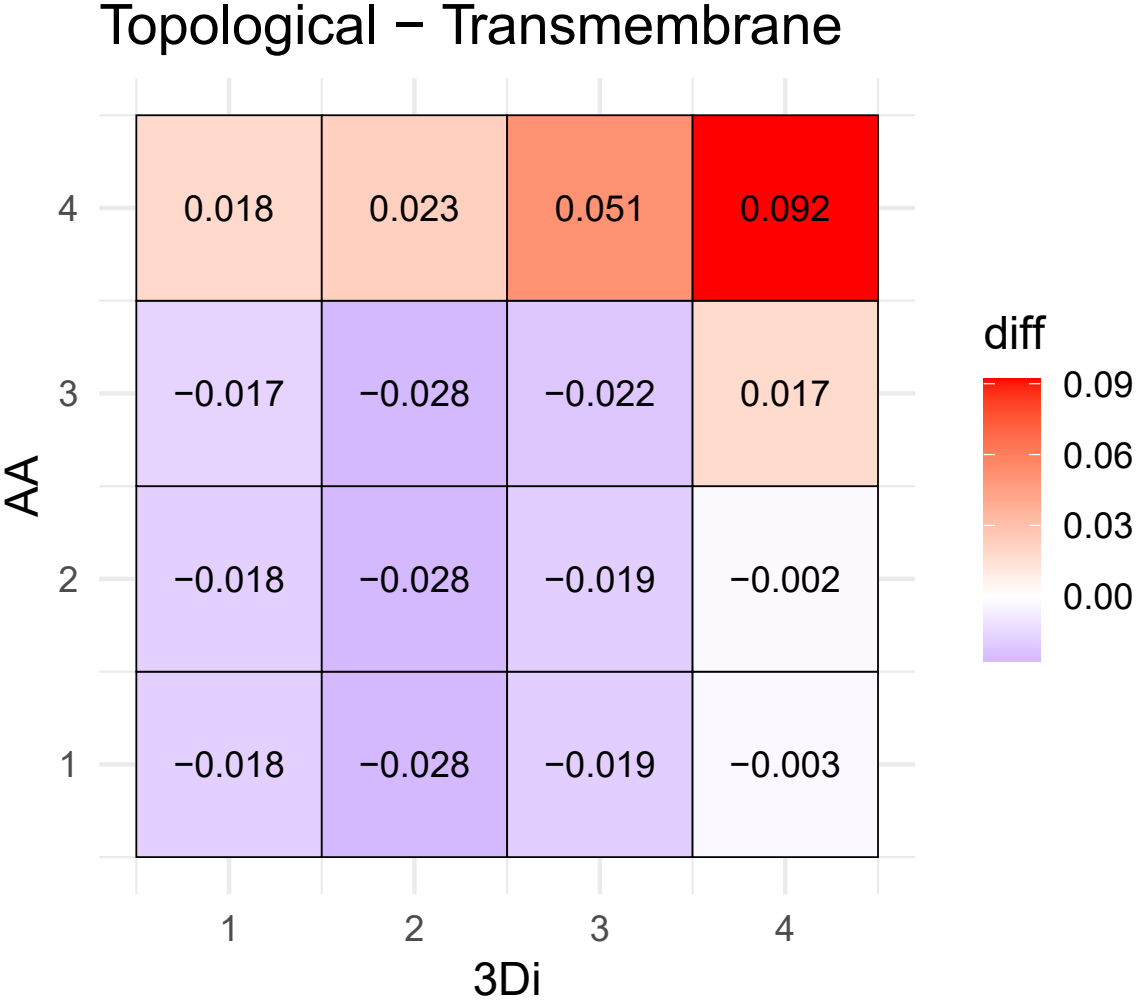
The difference between the left and right panels of Fig 9

## CONCLUDING REMARKS

In this study, we suggest 400-state models in which 20-state AA and 20-state 3Di characters are combined. Utilizing our current and previous theory (Seo and Thorne 2025), we can extend this model framework to a higher dimension covering codon sequences and protein function states. Due to the computational demands of 400-state models, the Type-P model offers a practical alternative that covers conventional partition analysis. Its computational efficiency permits the introduction of additional free parameters, which may improve model fit enough to dominate the disadvantages resulting from its unrealistic assumptions.

Recently, simulation studies predicting and/or generating protein structures have been widely conducted with the help of artificial intelligence. These structures occasionally correspond to AA sequences which are very distant from currently available sequences (Hayes et al. 2025). Also, the same AA sequences may produce different protein structures depending on simulation or experimental conditions (Matzke N.J. and Li C. 2026). We expect that phylogeny-based information will be helpful in obtaining more stable and reliable predictions of protein structure. In contrast to AA sequences, 3Di sequences more closely resemble ‘estimates’ than direct observations. Therefore, it is essential to take into consideration the uncertainty in structural estimation, and a likelihood approach based on statistical modeling is expected to be a powerful framework during the investigation. As a Bayesian framework has been adopted to estimate sequence alignment and phylogeny simultaneously (Redelings and Suchard 2005), the framework also would be able to simultaneously estimate 3Di characters, alignment and phylogeny. This type of simultaneous estimation will require additional modeling and will be further computationally intensive. We expect our Type-P model or its extended version will be one of the practical tools due to its fast computation.

There have been active investigations into protein function prediction (Boadu et al. 2025). Protein function is quite relevant to protein structure, but it may provide separate information for protein studies. If protein function can be quantized as in the case of 3Di characters, it would be possible to model the character which evolves with protein function. If enough empirical data of protein function are accumulated, we can perform likelihood-based investigation as we do with protein structural information. Statistical model development and comparison under a likelihood-based framework will continue to be important in related research fields.

## ACKNOWLEDGEMENTS

To obtain a large data set which was used for reconstructing D4061M data and to convert AA sequences to 3Di sequences with ProstT5, the authors used Python and R code generated by OpenAI’s ChatGPT (GPT-6). All program code generated by AI was carefully examined and verified by the authors, who take full responsibility for its correctness. ChatGPT was also used for limited language editing, such as checking spelling, punctuation, grammar and article usage, while maintaining the authors’ original wording and sentence structure. The authors thank Dongwook Kim and Sukhwan Park for providing 13 orthologous sequence datasets and their concatenated dataset.

## Notes

### Competing Interest Statement

The authors have declared no competing interest.

### Funding

- Korea Polar Research Institute: PE26060

